# Benchmarking computational methods for spatial multi-omics integration

**DOI:** 10.64898/2026.12.10.772854

**Authors:** Gangyi Xiao, Chuyao Wang, Yonghao Liu, Wendi Wang, Shuo Liang, Ji Qi, Yongrui Huang, Kai Zhang, Jieming Li, Yuexin Li, Jingbo Guo, Yuhan Zheng, Zhi Li, Zhikang Wang, Zhiyuan Yuan, Renchu Guan

**Author notes:** These authors contributed equally to this work (Gangyi Xiao, Chuyao Wang, Yonghao Liu). Corresponding authors: Zhi Li, Zhikang Wang, Zhiyuan Yuan, Renchu Guan.

## Abstract

Spatial multi-omics enables the study of complex biological processes in the tissue spatial context. Although numerous computational methods for spatial multi-omics integration have been developed, a comprehensive benchmark study remains lacking. Here, we benchmark 15 spatial multi-omics integration methods across 39 spatial multi-omics slices from 23 datasets, systematically evaluating their performance from five perspectives: integration quality, integration gain, robustness, scalability, and usability. Our study reveals that integrating multiple omics does not consistently outperform the best single-omics counterparts, with improvements observed in only 14% of evaluable comparisons. Given the complementary strengths of these methods, we provide practical recommendations to guide method selection. Moreover, to address the scalability limitations of existing methods, we develop Spatial-OEC, a lightweight strategy successfully applied to a slice containing over 650,000 cells. Together, our study provides a multidimensional assessment of existing spatial multi-omics integration methods, offering valuable insights for future algorithm development and practical application.

## 1. Introduction

Understanding complex biological processes requires characterizing the coordinated activities of multiple molecular layers within the spatial organization of tissues^1,2^. Recent advances in spatial multi-omics technologies have enabled the joint profiling of transcriptomes and proteomes (e.g., SPOTS^3^ and spatial CITE-seq^4^), transcriptomes and chromatin accessibility (e.g., spatial ATAC–RNA-seq^2^ and MISAR-seq^5^), and transcriptomes and histone modifications (e.g., spatial CUT&Tag–RNA-seq^2^) within the same tissue section. By capturing complementary molecular information, these technologies expand the scope of studies of cellular heterogeneity and tissue organization^6,7^. Computational integration methods combine these profiles into joint representations that support downstream analyses such as spatial domain identification^8^. The spatial domains can serve as a basis for uncovering relationships between molecular layers and their coordination within tissue architecture.

As spatial multi-omics integration methods increasingly diversify in their computational strategies, systematically benchmarking their capabilities becomes essential^8–10^. However, inconsistencies in the dataset selection, downstream clustering strategies, and evaluation metrics used across existing studies make it difficult to reliably compare their relative performance^8,9,11,12^. This challenge is compounded by the rapid expansion of spatial multi-omics technologies, which span increasingly diverse molecular combinations, profiling platforms, and tissue contexts^2–5^, raising questions about the generalizability of existing evaluations. More fundamentally, conventional evaluation frameworks focus on overall clustering performance, while overlooking a more fundamental question: to what extent does integrating multiple omics layers improve spatial domain identification over individual omics analyses?

To address these gaps, we developed a comprehensive benchmark evaluating 15 multi-omics integration methods across 39 spatial multi-omics slices from 23 datasets, spanning RNA–protein, RNA–chromatin accessibility, RNA–histone modification, and RNA–metabolite combinations. These datasets encompass 12 technologies, 9 tissues, and 2 spatial resolutions, with sample sizes ranging from 1230 to 653,918 observations. Focusing primarily on spatial domain identification, we evaluated integration performance using seven metrics spanning three complementary aspects: cluster agreement, spatial continuity, and marker score. We further examined their robustness under four types of molecular perturbations, the sensitivity to preprocessing and clustering strategies, computational scalability, and software usability. These complementary evaluations were then synthesized into practical guidelines for method selection based on data characteristics and analytical requirements.

Beyond conventional performance comparisons, we asked whether multi-omics integration improved spatial domain identification relative to matched single-omics references. Integration outperformed both references in only 29 of 208 evaluable comparisons based on the adjusted Rand index (ARI). And we found that gains in whole-section ARI could coexist with local losses. To address the computational challenges of integrating large-scale spatial multi-omics data, we developed Spatial Omics-wise Embedding Concatenation (Spatial-OEC), a lightweight and highly reproducible method for constructing spatially aware integrated representations from multi-omics data (see Methods). Spatial-OEC scaled to all 4 large datasets (up to 653,918 cells) and showed the highest agreement with the pathologist-reviewed spatial domain annotations on an RNA-ATAC human hippocampus section among the 6 methods that could handle this section. We further examined established evaluation practices and identified limitations in their ability to capture local changes in annotation agreement. Together, our benchmark provides a comprehensive evaluation framework for spatial multi-omics integration methods and practical guidance for method selection. It also highlights the need for integration methods that more consistently outperform matched single-omics references, preserve local agreement with reference annotations, and scale to larger datasets.

## 2. Results

### Benchmark framework for spatial multi-omics integration methods

Here, we evaluated 15 spatial multi-omics integration methods, including spaMultiVAE^10^, SpatialGlue^8^, SSGATE^13^, COSMOS^14^, MISO^9^, PRAGA^15^, SMOPCA^16^, soFusion^17^, SpaBalance^18^, MultiGATE^19^, SpaFusion^20^, SpaMICS^21^, SpatialCOC^22^, PRESENT^23^, and SpaMV^24^. These methods integrate molecular profiles of different omics, incorporating spatial coordinates where applicable to generate integrated representations, which are subsequently clustered using conventional algorithms (e.g., k-means^25^ and Leiden^26^) to identify spatial domains. We classified the 15 methods by algorithmic framework and multi-omics fusion strategy (Fig. 1a)^27^. The three framework categories were generative and probabilistic models, graph-based representation learning methods, and matrix factorization and hybrid approaches. The three fusion strategies were attention-guided fusion, subspace decomposition, and concatenation-based.

**Fig. 1.**
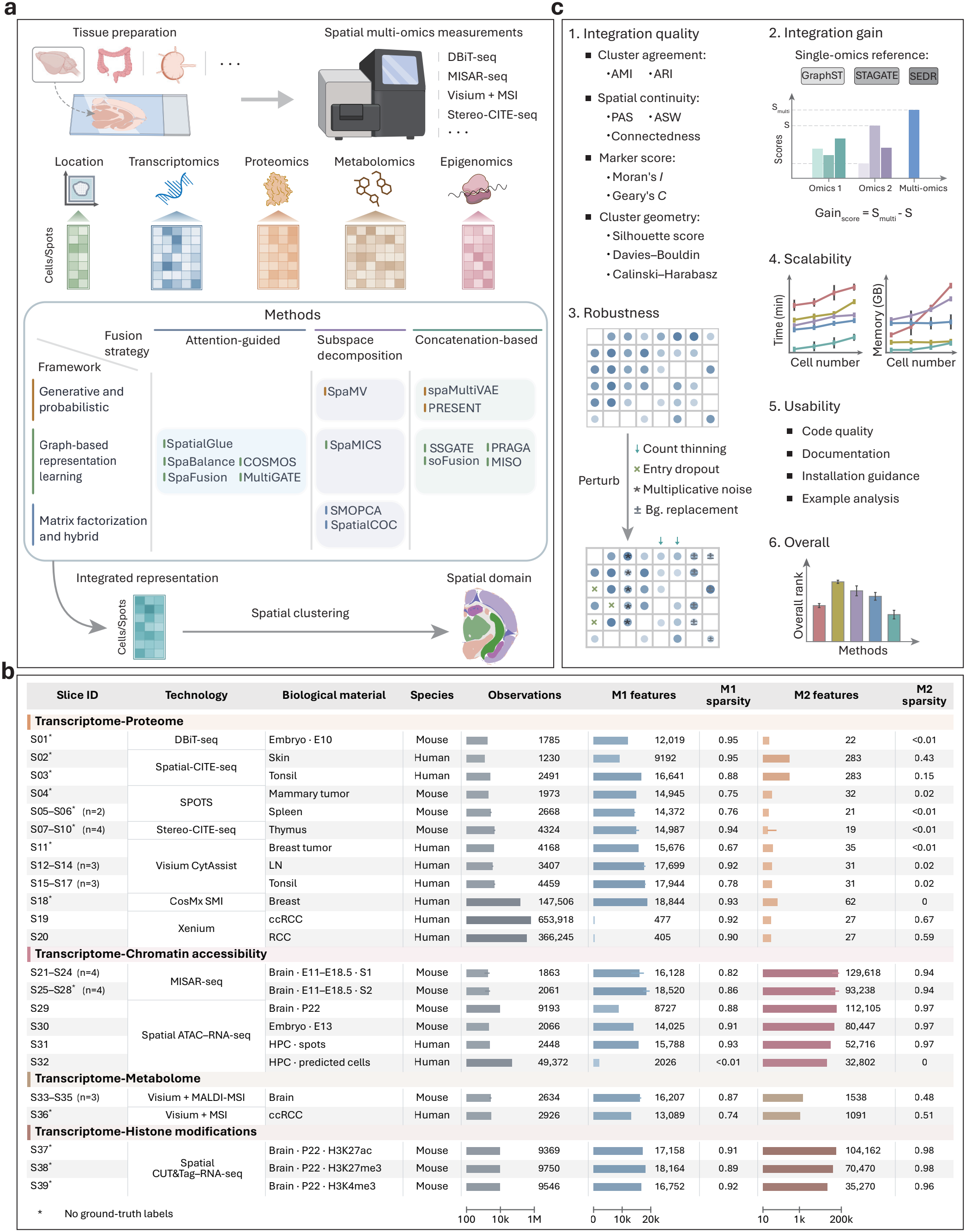
Overview of the benchmark for spatial multi-omics integration methods. **a**. Schematic of the spatial multi-omics integration task. Methods take spatial location and measured spatial omics for each observation (e.g., spot, cell) as input, and produce integrated representations. The clustering algorithms are then applied for multi-omics spatial domain delineation. The matrix classifies the 15 benchmarked methods by algorithmic framework (rows) and fusion strategy (columns). **b**. Characteristics of 23 datasets containing 39 sections used in this study. M1 denotes the transcriptome, and M2 denotes the paired modality indicated by the group heading. Observation and feature counts are reported after quality control and omics alignment, before feature selection or dimensionality reduction. The lengths of bars and numerical labels show medians across slices, and the lines span the observed minimum and maximum. Sparsity is defined as the fraction of zero-valued matrix entries. Predicted cells and subspots are derived observations. HPC, hippocampus; LN, lymph node; RCC, renal cell carcinoma; ccRCC, clear cell renal cell carcinoma. **c**. An overview of the evaluation perspectives and metrics. Five evaluation perspectives cover integration quality, integration gain, robustness, scalability, and usability. The overall ranking provides a composite assessment across these five perspectives. ARI, adjusted Rand index; AMI, adjusted mutual information; NMI, normalized mutual information; PAS, percentage of abnormal spots; ASW, average silhouette width in spatial coordinates.

To ensure broad coverage of spatial multi-omics technologies and biological contexts, we curated a collection of 23 spatial multi-omics datasets containing 39 slices from published studies and public resources. These datasets were derived from diverse spatial multi-omics platforms or combinations of spatial single-omics platforms, including DBiT-seq^28^, spatial CITE-seq^4^, and SPOTS^3^ for RNA–protein measurements; spatial ATAC–RNA-seq^2^ and MISAR-seq^5^ for RNA–chromatin accessibility measurements; combined Visium and MALDI-MSI^29^ for RNA–metabolite measurements; and spatial CUT&Tag–RNA-seq^2^ for RNA–histone modification measurements. Together, they represent diverse biological and computational settings, spanning tissues, profiling technologies, spatial resolutions, and dataset scales (Fig. 1b). Of the 39 slices, 19 had spatial domain annotations, while the remaining 20 unannotated slices were used for annotation-free evaluation. Four of the 39 slices were specifically used to assess computational scalability, three of which were newly annotated in this study, with the fourth remaining unannotated.

We established a comprehensive benchmarking framework to evaluate spatial multi-omics integration methods across five dimensions (Fig. 1c): (1) integration quality, assessed through cluster agreement, spatial continuity, marker score, and cluster geometry; (2) integration gain, quantified by differences in performance relative to matched single-omics references; (3) robustness, evaluated under controlled perturbations on molecular measurements; (4) scalability, assessed by runtime and peak memory usage; and (5) usability, evaluated based on code quality, documentation, installation guidance, and example analysis. Finally, we synthesized the results across these dimensions to characterize the strengths of individual methods.

### Benchmarking the integration quality on the annotated slices

We first evaluated the clustering performance of 15 methods across 16 annotated spatial multi-omics slices, spanning three omics combinations and four profiling technologies. We quantified the agreement between predicted clusters and reference annotations using the ARI^30^ and calculated the median ARI for each method across its evaluable slices (Fig. 2a). SpaFusion, SpatialCOC, and SSGATE ranked first by median ARI among methods using attention-guided fusion, subspace decomposition, and concatenation-based fusion, respectively. Among all evaluated methods, SpatialCOC achieved the highest median ARI (0.298) overall.

**Fig. 2.**
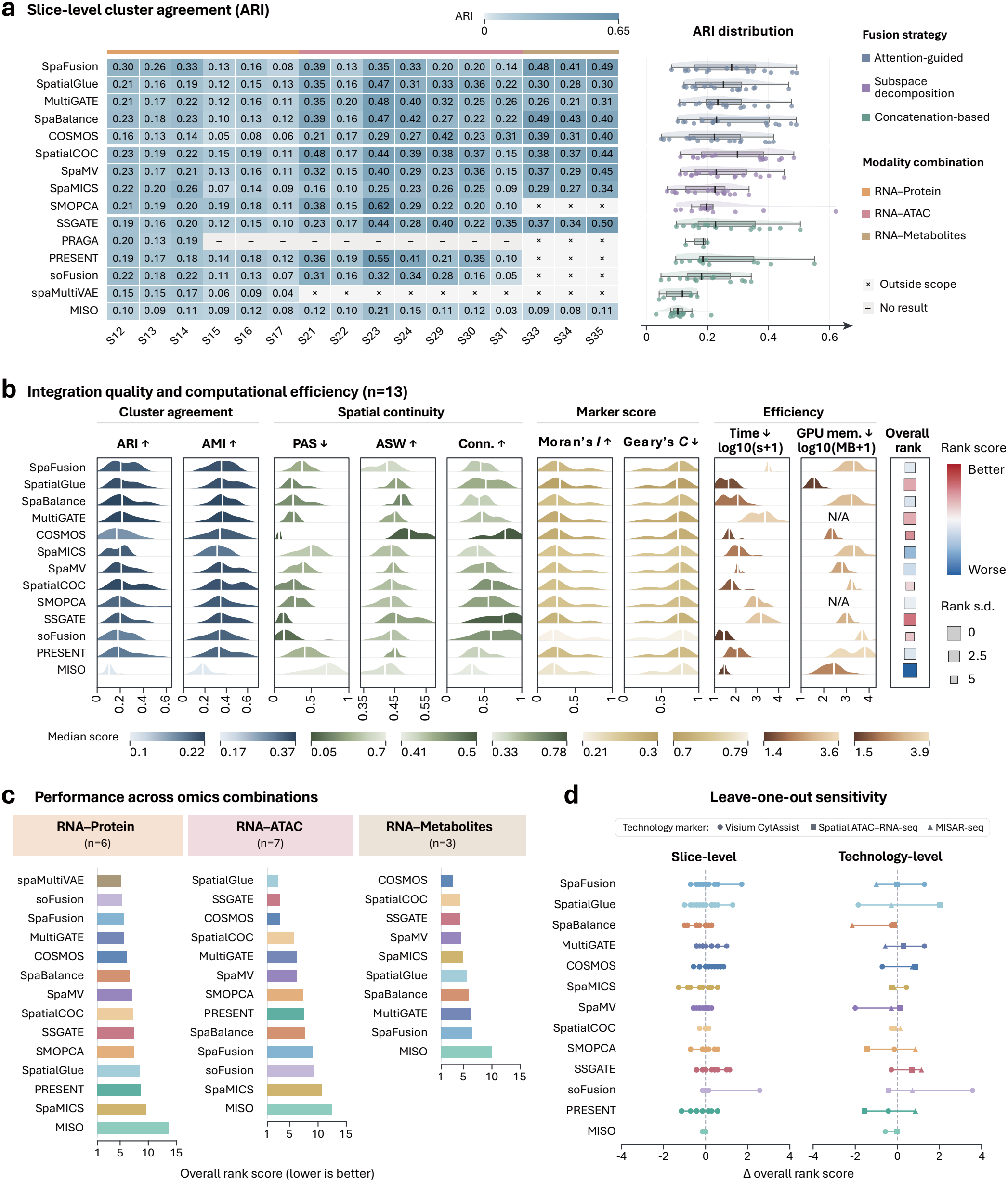
Evaluation of integration quality. **a**. Left: Heatmap of 5-seed mean ARI values of the 15 methods across 16 slices with annotation. Right: Distribution plots and box plots of the ARI values from each method, with each point in the overlaid swarm plot representing one of the 16 slices. Center line, median; box limits, interquartile range; whiskers, 1.5× interquartile range. **b**. Ridge plots of the performance of 13 methods across 13 slices on which most methods could be evaluated. White line marks the median values across slices. Squares indicate overall rank scores averaged across seven metrics; color represents the mean rank, and size reflects the standard deviation across metrics. Computational efficiency is shown for reference only and is excluded from the overall ranking. **c**. Bar plots of overall rank scores for complete-support methods, stratified by omics combination. **d**. Scatter plot of leave-one-out sensitivity at the slice and technology levels, respectively.

Several evaluated methods had restricted omics compatibility: spaMultiVAE was applicable only to RNA–protein data, whereas SMOPCA, soFusion, PRESENT, and PRAGA were not applicable to RNA–metabolite data. PRAGA also had incomplete computational results on multiple slices. Implementation details are described in Methods and Supplementary Note 1. We therefore selected 13 slices on which most methods could be evaluated to conduct a comprehensive assessment of integration quality (Fig. 2b). This assessment encompassed three components: cluster agreement, spatial continuity, and marker score, which jointly contributed to the overall integration quality ranking. Running time and GPU memory usage were also compared to characterize computational efficiency, but were not incorporated into the overall quality ranking. SpatialCOC ranked first in cluster agreement, COSMOS led all three spatial continuity metrics, and soFusion ranked first in the two marker score metrics. When the seven metrics were considered jointly, SSGATE achieved the best overall rank score (3.43). SpatialGlue also performed well in cluster agreement and had relatively low computational costs.

We next stratified the comparisons by the omics combination (Fig. 2c). Among methods with complete coverage for each combination, spaMultiVAE, SpatialGlue, and COSMOS had the lowest overall rank scores for RNA–protein, RNA–ATAC, and RNA–metabolite data, respectively. In a pooled analysis of 10 methods evaluated across all three omics combinations, COSMOS had the lowest overall rank score after aggregating the seven metrics over all 16 annotated slices (Supplementary Fig. 1).

The leave-one-slice-out analysis was performed to examine the sensitivity of the overall ranking to slice composition (Fig. 2d, left). Specifically, each of the 13 slices was omitted in turn, and the overall rank scores were recalculated using the remaining slices. The difference between the recalculated score and the full-cohort score reflected its sensitivity to the excluded slice. The leave-one-technology-out analysis followed a similar procedure (Fig. 2d, right). Overall rank scores generally changed little when individual slices were omitted from the full-cohort, whereas omitting an entire technology group produced larger shifts for several methods, suggesting that methods may exhibit preferences for particular profiling technologies. For example, excluding the Visium CytAssist group increased soFusion’s overall rank score and decreased SpaMV’s.

### Integration gains relative to single-omics references

We quantified integration gains as differences in performance between multi-omics integration and matched single-omics references. To construct these references, we independently applied three spatial representation learning methods—GraphST^31^, STAGATE^32^, and SEDR^33^—to each omics separately. For each slice and evaluation metric, we selected the best-performing eligible result within each omics as its reference (Fig. 3a). For slices with annotations, clustering performance was evaluated using the ARI and normalized mutual information (NMI). For slices without annotations, we instead assessed cluster geometry, spatial continuity, and partition stability across training seeds (see Methods).

**Fig. 3.**
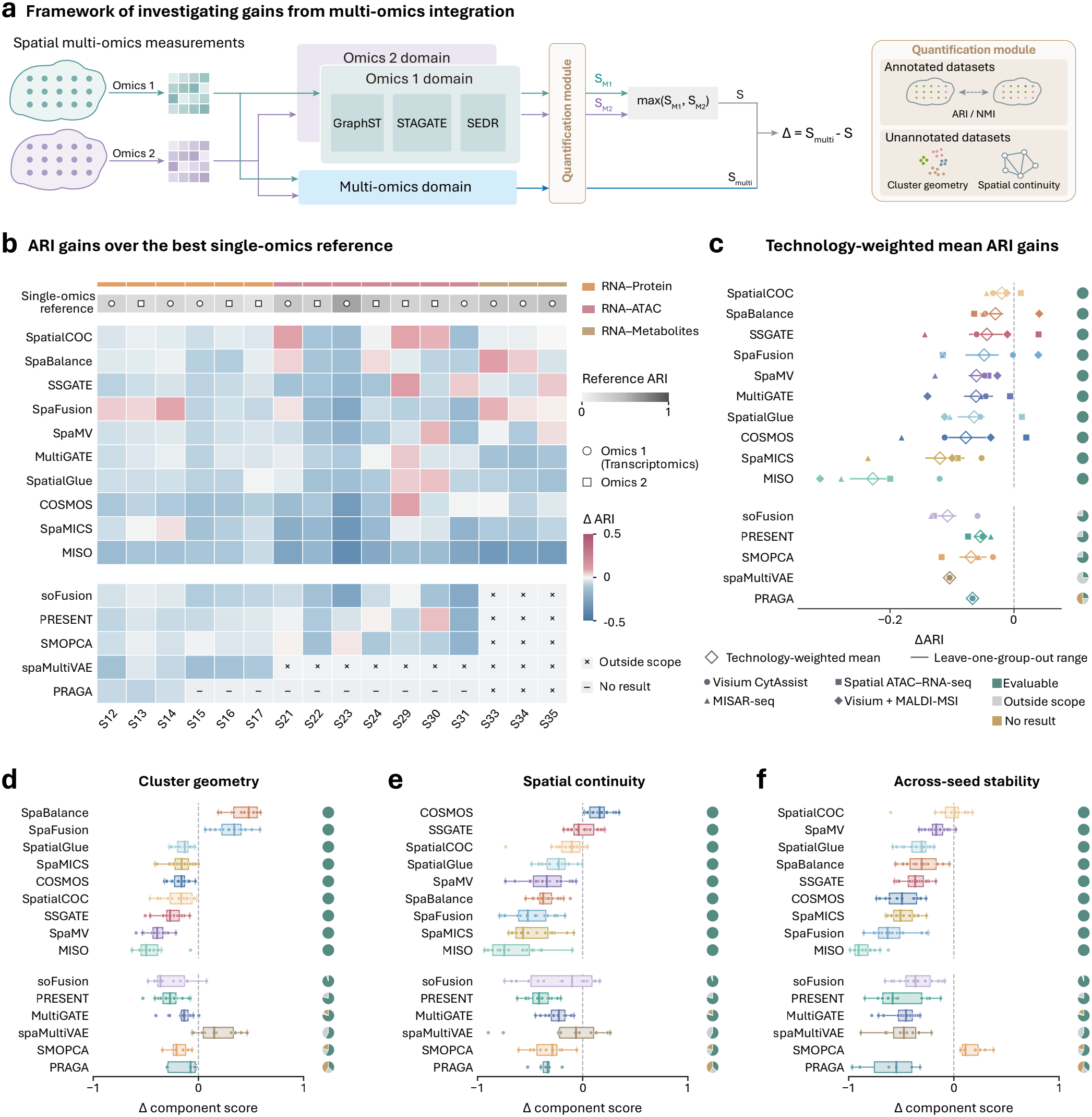
Evaluation of multi-omics integration gains relative to single-omics. **a**. Schematic of the methodology for assessing integration gains over single-omics methods. The best-performing method among GraphST, STAGATE, and SEDR was selected as the single-omics reference for each omics and slice, based on ARI/NMI for annotated slices or cluster geometry, spatial continuity, and across-seed partition stability at fixed number of domains for unannotated slices. **b**. Heatmap of ARI differences between multi-omics integration methods and the single-omics references across 16 slices with annotations. The top strip indicates reference ARI values and the selected reference omics (circle, omics 1 (RNA); square, Omics 2). **c**. Scatter plot of technology-wise ARI gains. Filled symbols represent the mean ARI gains within each technology, while open diamonds indicate the mean values across the 4 technologies. Lines span leave-one-technology-out means. **d–f**. Box plots of integration gains in geometry (**d**), spatial continuity (**e**), and cross-seed stability (**f**). Each dot represents one of the 19 slices without annotations. Center line, median; box limits, interquartile range; whiskers, 1.5× interquartile range. Pie charts showing the execution success rates of different methods. For **d**–**f**, metrics are first direction-aligned. Within each dataset, values from all valid integrated methods and reference methods across the 5 domain numbers were scaled using the 5th and 95th percentiles and clipped to [0, 1]. The normalized metrics were then averaged within each run.

Clustering based on integrated representations achieved higher ARI than both single-omics references in only 29 of the 208 evaluable comparisons (14%; Fig. 3b), and exceeded at least one of the two references in only 101 comparisons (49%; Supplementary Fig. 2a). The ARI scores for the integration methods and their matched single-omics references are shown in Supplementary Fig. 2b. Repeated analysis using NMI yielded a similar pattern of integration gains (Supplementary Fig. 2c–e). To assess the sensitivity of integration gains to reference selection, we excluded GraphST, STAGATE and SEDR in turn from the candidate methods for both omics modalities and recalculated the gains in Supplementary Fig. 2f.

We next examined how integration gains varied across technologies. When technologies with evaluable results were weighted equally for each method, all methods had negative mean ARI gains relative to the better single-omics reference (Fig. 3c). Among the 10 methods evaluated across all four technologies, SpatialCOC had the least negative mean gain (−0.020), followed by SpaBalance (−0.030). Positive ARI gains nevertheless occurred in specific method–technology combinations. SSGATE, COSMOS, SpatialGlue, and SpatialCOC showed positive mean gains on spatial ATAC–RNA-seq inputs, whereas SpaBalance and SpaFusion showed positive mean gains on Visium–MALDI-MSI inputs (Fig. 3c and Supplementary Fig. 3a). In leave-one-technology-out analyses, the change in mean ARI gains varied by method (Supplementary Fig. 3b).

Finally, we evaluated integration gains across 19 unannotated slices using three evaluation components: clustering geometry, spatial continuity, and partition stability across training seeds. Among the nine methods with complete evaluation coverage, only SpaBalance and SpaFusion showed positive median gains in clustering geometry, whereas COSMOS and SpatialCOC showed positive median gains in spatial continuity and partition stability, respectively (Fig. 3d–f). We also assessed sensitivity to the choice of target cluster count by recalculating integration gains after omitting each tested count in turn (Supplementary Fig. 4). These results indicate that improvements in clustering geometry do not necessarily translate into greater spatial continuity or higher stability. Therefore, the performance of spatial multi-omics integration methods should be evaluated using multiple complementary metrics rather than relying on a single metric alone.

### Robustness assessment of integration methods

To assess the robustness of the integration methods, we applied four perturbation mechanisms—count thinning, entry dropout, background replacement, multiplicative noise—to the RNA and protein measurements from human lymph node section A1 (S12). For each perturbation mechanism, we crossed six strength levels for RNA and six for protein, including five non-zero levels and one unperturbed level, yielding 36 combinations (Fig. 4a and Supplementary Fig. 5). For each perturbation condition, we generated five realizations using different random seeds to account for stochasticity (Methods and Supplementary Note 2).

**Fig. 4.**
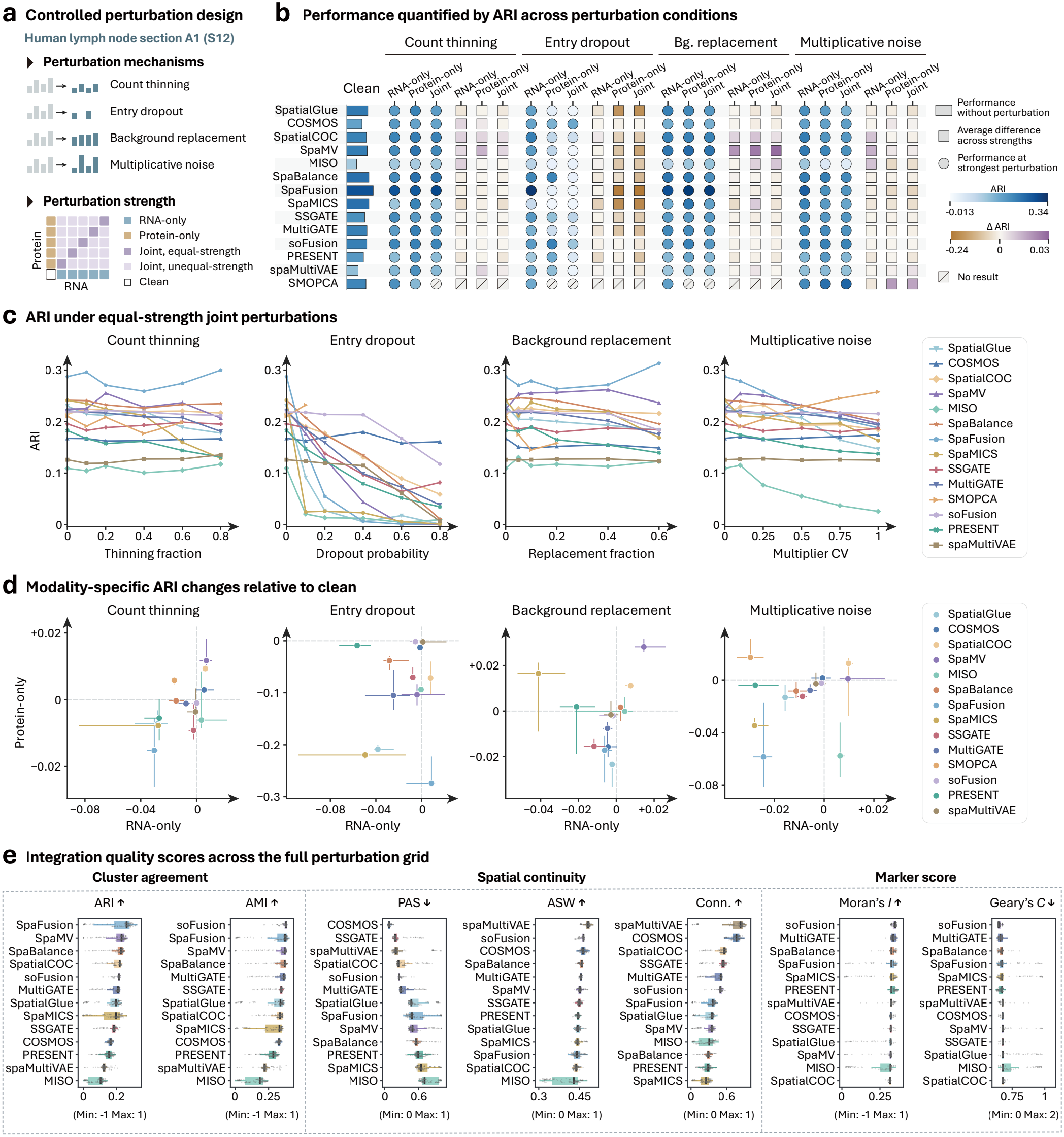
Evaluation of robustness under perturbations. **a**. Schematic illustrating the perturbation simulation, comprising four perturbation mechanisms. Each mechanism was tested at five perturbation strengths, alongside an unperturbed condition, yielding 36 conditions across the two omics. **b**. Performance across four perturbation mechanisms. Blue bars show ARI scores without perturbation. Circles show 5-seed median ARI under the maximum perturbation strength, whereas squares show range-normalized ΔARI (perturbed minus unperturbed), calculated by integrating clean-relative ARI changes over the tested strength range and taking the median across 5 seeds. Bg., background. **c**. Line plots showing 5-seed median ARI across different perturbation strengths applied equally to both omics. Four perturbation mechanisms are illustrated respectively. **d**. Scatter plot of ARI difference relative to unperturbed data under single-omics perturbation. Coordinates and intervals show the median and interquartile ranges of ARI differences across 5 perturbation strengths. Four perturbation mechanisms are illustrated respectively. Dashed lines mark zero change. **e**. Box plots showing integration quality metrics under four perturbation mechanisms, each comprising 36 combinations of RNA and protein perturbation strengths. Each dot in the overlaid swarm represents the median across available perturbation realizations for one of the 141 perturbation conditions. Center line, median; box limits, interquartile range; whiskers, 1.5× interquartile range. Arrows indicate favorable directions. Conn., connectedness.

We first compared the 14 methods using the median ARI at the strongest perturbation strength and the range-normalized ARI change relative to clean data across the tested perturbation strengths (Fig. 4b and Methods). PRAGA was excluded because its embeddings were non-finite under perturbations. Notably, perturbations did not necessarily degrade clustering performance; in several conditions, they even improved clustering results, with SpaMV showing a range-normalized ARI change of +0.028 under joint background replacement. SpaMV also exhibited relatively robust performance under count thinning and multiplicative noise, and SpatialCOC maintained relatively stable performance across these three perturbation mechanisms. By contrast, SpaFusion, which achieved the highest ARIs on unperturbed data, generally showed larger declines under perturbations.

When RNA and protein were perturbed at equal strengths, entry dropout produced the largest ARI declines for nearly all methods (Fig. 4c). ARIs declined sharply for SpaFusion and SpaMICS even at relatively low dropout levels and approached zero at the highest level. COSMOS was the notable exception, maintaining relatively stable performance as entry dropout increased and consequently achieving the highest ARI among all methods at the maximum dropout level. Across equal-strength joint perturbation, SpaFusion and SpaMV performed well on cluster agreement metrics, COSMOS and spaMultiVAE on spatial continuity metrics, and soFusion and MultiGATE on RNA marker spatial autocorrelation metrics (Supplementary Fig. 6).

We next compared the effects of perturbing RNA and protein separately (Fig. 4d). Notably, SpatialCOC maintained relatively stable ARI under most RNA-only perturbation mechanisms. At matched perturbation strengths, most methods showed larger ARI declines with RNA-only than with protein-only perturbations for count thinning and background replacement, whereas the opposite pattern was observed under entry dropout (Supplementary Fig. 7). In the unequal-strength comparisons, entry dropout also led to larger ARI declines when the stronger perturbation was applied to protein (Supplementary Fig. 8). Interestingly, some perturbations were associated with improved clustering performance in certain methods, as exemplified by the positive ARI change of SpaMV under joint background replacement. These observations suggest that appropriately designed perturbations may also serve as potential data augmentation strategies, offering an additional direction for future multi-omics integration method development.

To summarize performance across perturbation mechanisms and strengths, we calculated the median of each evaluation metric across the available realizations for each condition (Fig. 4e). The leading methods on cluster agreement metrics shifted slightly relative to the unperturbed setting, with SpaMV and SpaBalance among the better performers under perturbation. COSMOS and SSGATE continued to perform well on spatial continuity metrics, suggesting that a larger receptive field may inherently offer resilience to low-quality data.

We next examined the sensitivity of the integration methods to upstream molecular feature selection and downstream clustering algorithms. Specifically, to assess feature selection sensitivity, we compared three workflows that selected highly variable features, spatially variable features, or retained all quality-controlled features across 12 methods and 13 annotated slices (see Methods). Mean ARI varied little across workflows for most methods, with larger differences for some method–selection pairs (Supplementary Fig. 9a, b). Most methods were relatively insensitive to feature selection strategies, with only SMOPCA and SpaFusion showing highest mean ARI values for highly variable features. And SpaMV, SpatialCOC, and SpatialGlue yielded lower mean ARIs when retaining all quality-controlled features (Supplementary Fig. 9c). A more comprehensive assessment of how feature selection strategies affect spatial domain clustering in terms of clustering agreement, spatial continuity, and marker score was illustrated in Supplementary Fig. 10.

To assess the sensitivity to downstream clustering algorithms, we applied k-means, Leiden, Gaussian mixture model (GMM), and spectral clustering to the same integrated embeddings generated by the integration methods across 13 methods on 13 annotated tissue sections. Method rankings were similar within distribution-oriented (k-means and GMM) and graph-based (Leiden and spectral) clustering approaches, consistent with their theoretical connections through small-variance asymptotics^34^ and graph partitioning^35^, respectively (Supplementary Fig. 11a–c). SpaFusion had higher mean ARIs with distribution-oriented clustering, and the preference of SpaFusion is consistent with its centroid-based soft-assignment objective. SpatialGlue, SpaMV, SpaMICS, and PRESENT had higher mean ARIs with graph-based clustering (Supplementary Fig. 11d–f). Across these analyses, mean ARI varied little across feature-selection workflows for most methods, and the choice of clustering algorithm changed the relative ranking of several methods.

### Scalability of integration methods

We benchmarked the scalability of the 15 existing integration methods and Spatial-OEC on simulated RNA–protein datasets ranging from 900 to 57,600 spots (Fig. 5a and Supplementary Note 3). We measured run time and peak memory usage during representation construction. At 57,600 spots, only 8 of the 16 methods completed all five runs within the time limit of 24 h per run. Across the tested range, SMOPCA’s median runtime increased from 6.4 min at 900 spots to 18.2 h (Fig. 5a), and its median peak CPU memory usage increased from 0.99 to 241.5 GB (Supplementary Fig. 12). PRESENT’s median peak GPU memory usage remained approximately 0.55 GB across all tested sizes (Fig. 5a). This pattern is consistent with PRESENT’s graph minibatch training on the GPU and full-dataset embedding inference on the CPU.

**Fig. 5.**
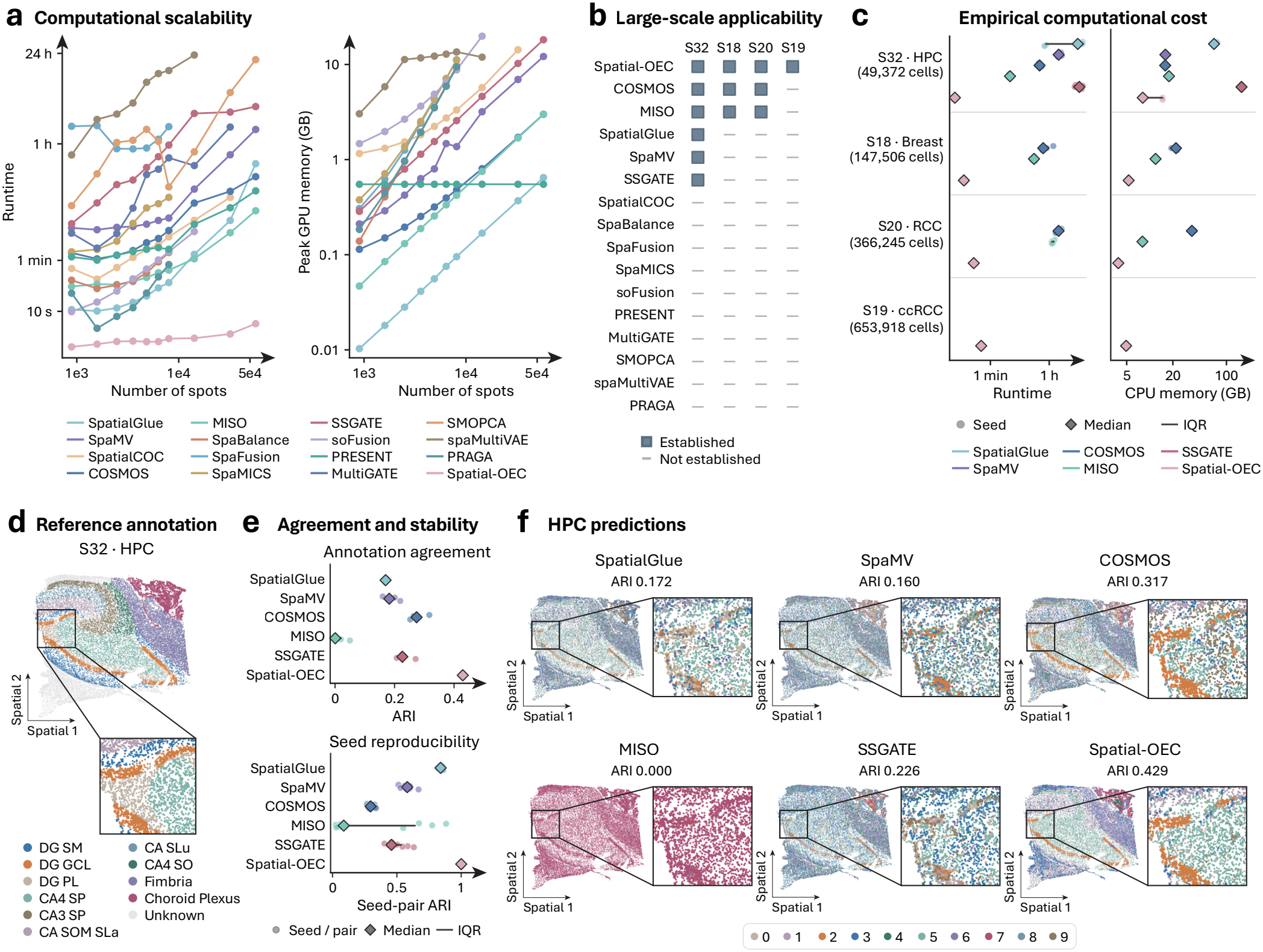
Evaluation of scalability on large-scale datasets. **a**. Line plot of 5-seed median running time and GPU memory usage for simulated RNA–Protein datasets with varying numbers of spots. **b**. Large-scale applicability. **c**. Scatter plot of empirical computational cost across 5 independent runs with different random seeds, with runtime and peak CPU memory usage illustrated respectively. Diamonds indicate the 5-seed medians; lines indicate the interquartile ranges. **d**. Annotation of the HPC slice. Layers were annotated with the reference to SuperFocus and validated by a pathologist. DG SM: stratum moleculare of dentate gyrus; DG GCL: granule cell layer of dentate gyrus; DG PL: polymorphic layer of dentate gyrus; CA4 SP: stratum pyramidale of cornu ammonis 4; CA3 SP: stratum pyramidale of cornu ammonis 3; CA SOM SLa: somatostatin and stratum lacunosum of cornu ammonis; CA SLu: stratum lucidum of cornu ammonis; CA4 SO: stratum oriens of cornu ammonis 4; Fimbria: fimbria-fornix complex. **e**. Top: Scatter plot of ARI against the annotation across 5 training seeds. Bottom: Scatter plot of ARI values across 10 dependent seed pairs. Diamonds mark the median across 5 runs (top) or 10 seed pairs (bottom). Lines show the corresponding interquartile ranges. **f**. Cell-level predictions from the six successfully executed methods (seed 0).

To support representation construction at larger scales, we developed Spatial-OEC, a lightweight method that concatenates a standardized, dimension-balanced multi-omics representation with neighborhood means computed separately at one to five graph hops (see Methods). On the simulated dataset with 57,600 spots, Spatial-OEC constructed representations in a median of 6.05 s (Fig. 5a). We then assessed computational feasibility on four large tissue sections containing 49,372–653,918 cells (Fig. 5b,c). Spatial-OEC, COSMOS, MISO, SpatialGlue, SpaMV, and SSGATE yielded evaluable results on the human hippocampus section (HPC). Spatial-OEC, COSMOS, and MISO also yielded evaluable results on the breast section and the renal cell carcinoma (RCC) section containing 366,245 cells. Spatial-OEC was the only method to yield evaluable results on all four sections, including the largest, a clear cell renal cell carcinoma (ccRCC) section.

On the HPC section, we evaluated the six methods against pathologist-reviewed manual spatial domain annotations available for 39,986 of the 49,372 cells (Fig. 5d,e). At a fixed cluster count of 10, Spatial-OEC achieved the highest median ARI against the annotations across five runs and produced identical partitions across training seeds (Fig. 5e and Supplementary Fig. 13). In the run shown in Fig. 5f (training seed 0), Spatial-OEC achieved an ARI of 0.429, followed by COSMOS at 0.317. The median ARI for COSMOS across the five runs was 0.274.

On the RCC and ccRCC sections, we evaluated the predicted partitions against manual histopathological annotations covering all 366,245 and 653,918 cells, respectively. On RCC, we fixed the cluster count at six to match the six annotated regions (Supplementary Fig. 14a,b). Spatial-OEC achieved the highest median ARI across five runs (0.282), followed by COSMOS (0.146) and MISO (0.044) (Supplementary Fig. 14c). On ccRCC, Spatial-OEC achieved an ARI of 0.173 at K = 8 in the run shown (training seed 0; Supplementary Fig. 15). Spatial-OEC produced identical partitions across training seeds on RCC at K = 6 and on the unannotated breast section at each of the five tested cluster counts (Supplementary Figs. 14d and 16b). The breast maps illustrate how the inferred partitions varied with cluster count (Supplementary Fig. 16c). At four of the five cluster counts, Spatial-OEC achieved a higher median embedding silhouette score than both COSMOS and MISO (Supplementary Fig. 16b).

Overall, these results demonstrate that computational scalability is an important determinant of the practical application of spatial multi-omics integration methods. This constraint is likely to become increasingly consequential as spatial omics technologies advance toward higher spatial resolutions and larger tissue coverage. Computational feasibility constrained the choice of integration methods for large tissue sections. Spatial-OEC illustrates how lightweight representation construction without stochastic model training can support spatial multi-omics integration on sections containing hundreds of thousands of cells.

### Benchmark summary and practical guidance

We summarized the performance of 15 spatial multi-omics integration methods across five dimensions — integration quality, integration gain, robustness, scalability, and usability (Fig. 6a and Supplementary Note 4). For the 10 methods with scores in all five dimensions, we calculated an overall score as the equally weighted mean of the five normalized scores. SpatialCOC had the highest overall score (0.704), followed by COSMOS (0.692) and SpatialGlue (0.641). Among these three methods, SpatialCOC scored highest for integration gain and usability, COSMOS for integration quality and robustness, and SpatialGlue for scalability. COSMOS also had the highest range-normalized ΔARI under joint entry dropout (Fig. 4b). SSGATE had the highest integration-quality score among eligible methods. Its peak CPU memory measurements counted shared pages more than once, so SSGATE was excluded from the scalability and overall rankings. Supplementary Fig. 17 shows the evaluation coverage for each comparison.

**Fig. 6.**
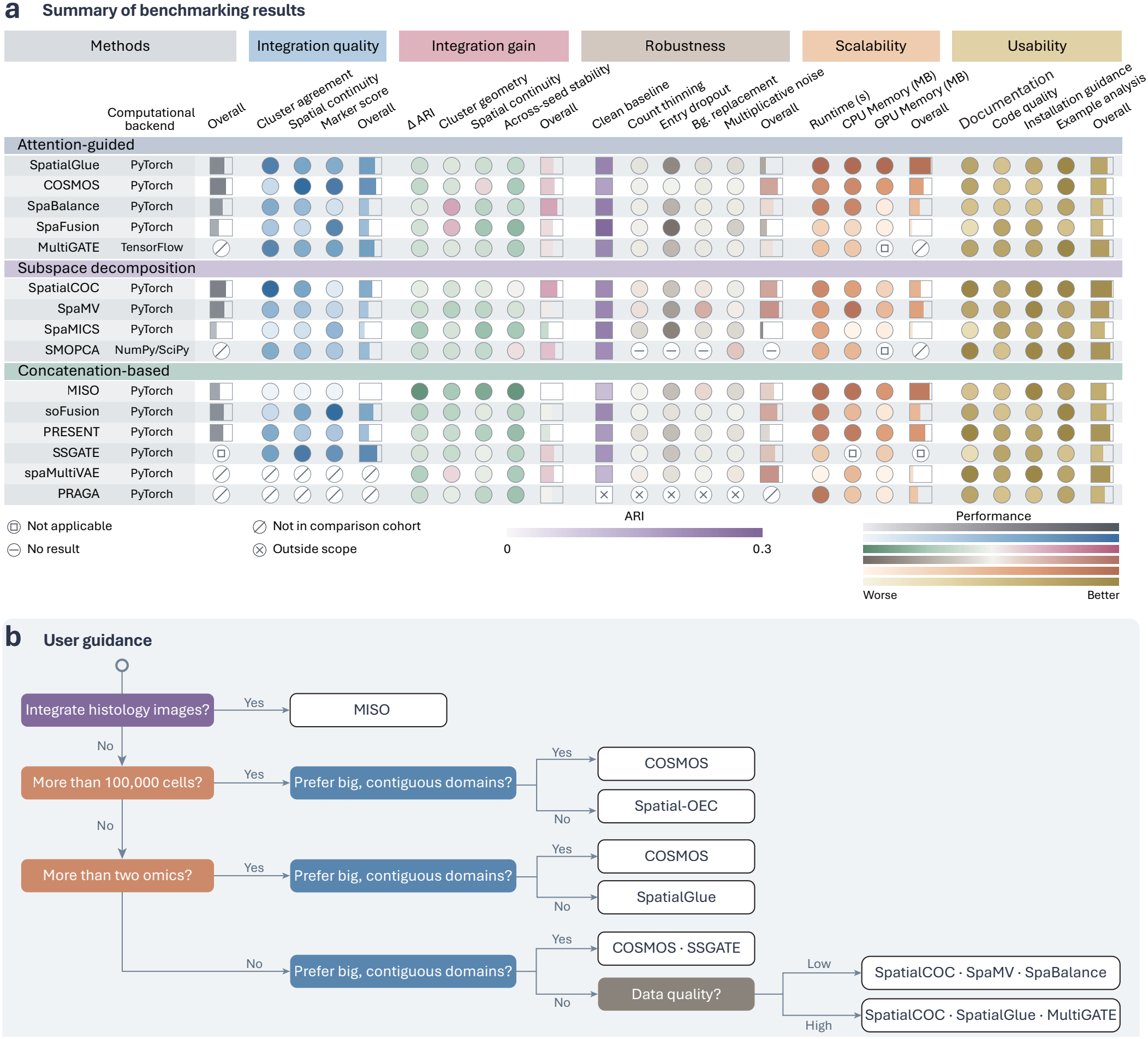
Overview of method performance and user guidance. **a**. Methods are grouped by fusion strategy, and the computational backend of each method is indicated. Five evaluation perspectives are shown: integration quality, integration gain, robustness, scalability, and usability. Circles show performance on individual evaluation components within each perspective, whereas bars represent normalized scores aggregated across all components within the corresponding perspective. The square indicates ARI under unperturbed conditions, serving as a baseline reference for assessing robustness, and is not included in the overall robustness score. **b**. Flowchart of practical method recommendation.

Our benchmark informs method selection for paired spatial omics data according to dataset size, analytical objectives, and sensitivity to measurement noise (Fig. 6b). For sections with more than 100,000 cells, Spatial-OEC is a scalable option. COSMOS is a candidate when large, contiguous domains are a priority and computational resources permit its use at the target size. For smaller sections, COSMOS and SSGATE are candidates when spatial continuity is a priority. SpatialCOC, SpatialGlue, and MultiGATE are candidates for high-quality measurements. When robustness to measurement noise is a priority, the controlled perturbation results support considering SpatialCOC, SpaMV, and SpaBalance.

For input configurations beyond those evaluated here, documented software capabilities provide additional options. MISO supports integration of hematoxylin and eosin (H&E) images with molecular measurements^9^, and SpatialGlue_3M is designed for integration of three molecular modalities^8^.

### Whole-section ARI gains can coexist with local losses

Whole-section ARI summarizes agreement between predicted spatial domains and reference annotations. To quantitatively conduct a complementary spot-level analysis, we constructed spatial domain annotation from the clusters predicted by the integrated and matched single-omics methods. Specifically, we derived consensus clusters from five independent training runs and matched them to the supplied annotations (see Methods). For each spot, we compared the annotation agreement across the multi-omics delineated spatial domain and the two single-omics references. Spots were classified as rescued if only the integrated prediction agreed with the annotation, lost if either single-omics reference agreed but the integrated prediction did not, and retained if the integrated prediction and at least one single-omics reference agreed. Spots with no agreement across the three predictions were classified as no agreement, whereas those lacking a supported consensus assignment in any prediction were classified as “no consensus” (Supplementary Note 5).

In an RNA–protein human lymph node section (S12), SpaFusion achieved a whole-section ARI gain of 0.051, with 8.8% of annotated spots rescued and 7.6% lost (Fig. 7a, b). However, in an RNA–ATAC mouse brain section (S29), SSGATE achieved a whole-section ARI gain of 0.130, with 7.0% of annotated spots rescued and 21.9% lost (Fig. 7c, d). We extended the spot-level analysis to all evaluable methods on the same two sections. Across the 28 method–section comparisons, Spearman’s correlations^36^ between whole-section ARI gain and the proportions of rescued and lost spots were 0.462 and 0.032, respectively (Fig. 7e–g). However, neither correlation reached statistical significance, suggesting that the magnitude of whole-section clustering improvement did not reliably reflect the extent of local annotation gains or losses.

**Fig. 7.**
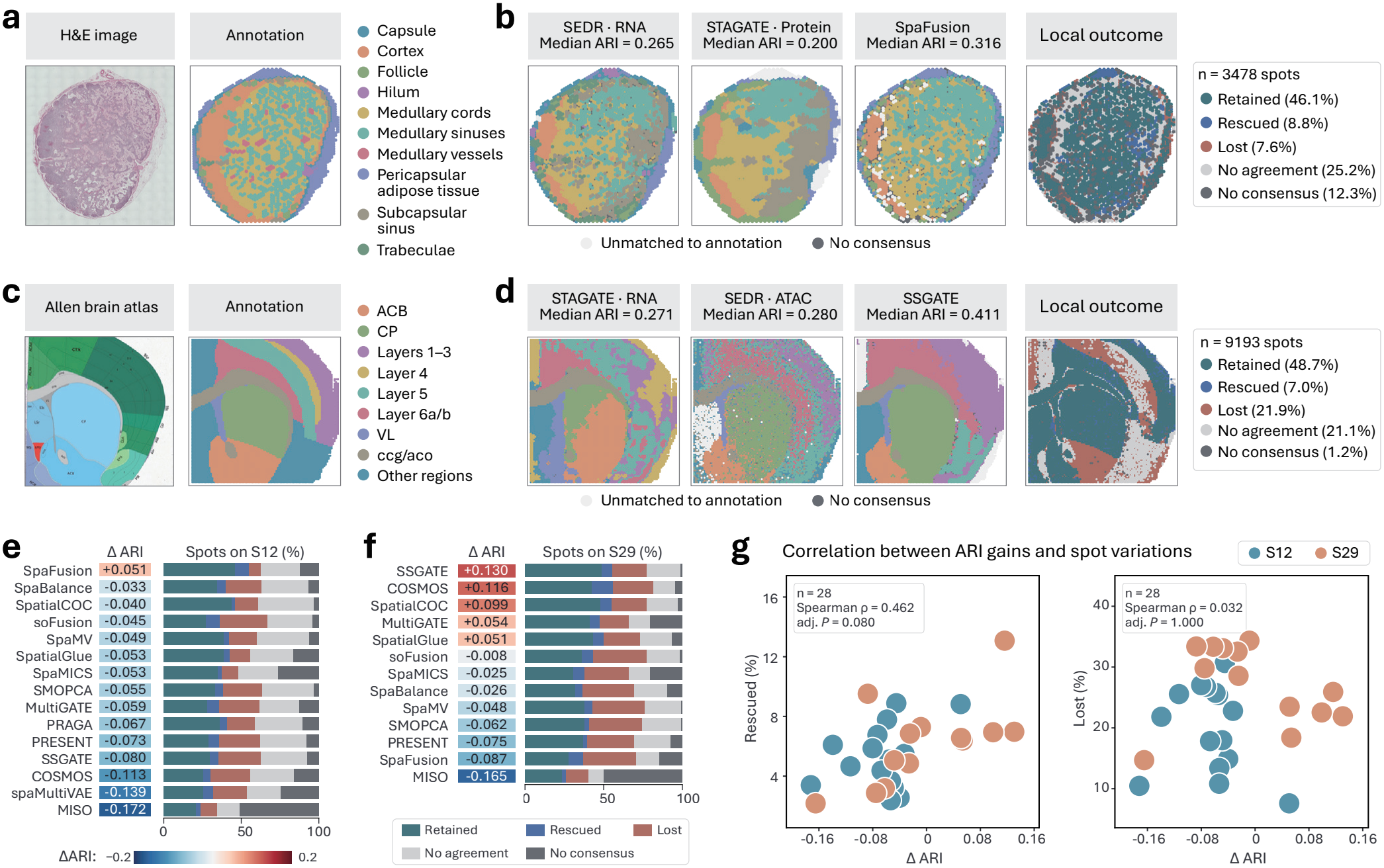
Global agreement gains coexist with local losses. **a**. H&E image reference and manual annotation for human lymph node section A1 (S12). **b**. From left to right: spatial domains delineated by the single-omics methods with the highest 5-seed median ARI (SEDR for transcriptomics and STAGATE for proteomics); spatial domains delineated by the multi-omics integration method with highest 5-seed median ARI gain (SpaFusion); and spatial distributions of spot-level annotation variation. **c**. Allen brain atlas reference (https://atlas.brain-map.org/) and manual annotation for P22 mouse brain section (S29). **d**. From left to right: spatial domains delineated by the single-omics methods with the highest 5-seed median ARI (STAGATE for transcriptomics and SEDR for chromatin accessibility); spatial domains delineated by multi-omics integration method with the highest 5-seed median ARI gain (SSGATE); and spatial distributions of spot-level annotation variation. In **b** and **d**, the spatial-domain maps show consensus partitions derived from 5 training seeds, and the ARI values above the maps are the medians of the 5 individual-run ARIs. **e**. Left: heatmap of 5-seed median ARI gains against the best single-omics reference. Right: stacked bars show the proportions of spot-level variation from 15 methods on S12. **f**. Left: heatmap of 5-seed median ARI gains against the best single-omics reference. Right: stacked bars show proportions of spot-level variation from 13 methods on S29. **g**. Association between 5-seed median ARI gains and the percentage of rescued or lost spots in S12 and S29. Each point represents one of the 28 method–dataset combinations, colored by slice ID. Spearman’s correlation coefficients were reported alongside two-sided asymptotic *P* values adjusted using Holm’s procedure. adj., adjusted.

These observations do not diminish the value of established whole-slice clustering metrics. Rather, they highlight a complementary aspect of integration performance: improvements in global clustering agreement do not necessarily translate into uniformly improved local cluster agreement. As spatial multi-omics studies increasingly address fine-scale tissue organization, considering the spatial distribution of local agreement changes alongside established whole-slice metrics may provide a more comprehensive assessment of integration outcomes. This distinction may also inform future algorithm development, encouraging the development of integration methods that account for spatially heterogeneous gains and losses while optimizing overall clustering performance.

## 3. Discussion

In this study, we benchmarked 15 spatial multi-omics integration methods across 39 slices from 23 datasets, and found that different methods offer distinct advantages. These findings informed a practical workflow for selecting methods according to data characteristics, analytical objectives, and computational requirements (Fig. 6b). Our findings also highlight three priorities for future work—achieving more consistent gains over matched single-omics references, scaling integration to larger tissue sections, and assessing local agreement with reference annotations alongside whole-section metrics.

A central finding of our benchmark is that multi-omics integration rarely outperformed both matched single-omics references in ARI comparisons. One possible explanation is that alignment objectives that emphasize shared signals may attenuate omics-specific information. Partial information decomposition^37^ could help distinguish shared, modality-specific, and synergistic information about spatial domains and assess what is retained after fusion. A related challenge is omics competition, which can limit what a model learns from individual omics layers during joint training^38^. Adaptive balancing of omics contributions offers one approach to addressing this problem^39^. Furthermore, future models could move beyond globally shared fusion weights toward region-aware omics fusion, dynamically adjusting the contribution of each omics according to local tissue context and measurement quality.

Beyond integration effectiveness, our benchmark highlighted computational scalability as a practical limitation, even among the relatively few available technologies offering cell-resolution spatial multi-omics measurements. As spatial profiling technologies advance in resolution and tissue coverage, individual sections may contain hundreds of thousands or even millions of observations, necessitating more memory-efficient algorithms and optimized software implementations. Meanwhile, cell-level resolution may not always be necessary for niche- or domain-level analyses, for which patch-level representations offer an alternative. The increasing availability of multi-section datasets will also require methods to address batch effects. In parallel, the expansion of molecular modalities will require more flexible and scalable frameworks capable of accommodating heterogeneous feature spaces and complex cross-omics relationships.

Our local analyses also highlight the need for finer-grained evaluation of spatial integration outcomes. Established global metrics remain essential for characterizing overall clustering performance, while complementary local assessments can reveal how integration gains and losses are distributed across tissue regions. Building on such multiscale evaluations, future studies could further examine the preservation of local tissue structures, cellular neighborhoods, and domain boundaries, providing a more detailed characterization of integration performance across spatial scales. Such complementary assessments would enrich future benchmarking frameworks and better support the evaluation of methods in increasingly fine-grained spatial analyses.

Several considerations define the scope of this benchmark. First, our evaluation primarily focused on spatial domain identification. Other downstream applications may favor different integration strategies. Second, the available public datasets did not allow rigorous assessment of method preferences across profiling platforms and tissue types. Such comparisons would require matched serial sections from the same tissue sample profiled using different technologies, together with larger collections of different tissues profiled on the same technology. Future datasets with such designs will enable more systematic evaluation of method generalizability and preferences.

Overall, this study established a comprehensive benchmarking framework for spatial multi-omics integration, providing a systematic resource for method evaluation and comparison, guiding method selection for researchers, and offering insights for algorithm developers. We foresee that these efforts will facilitate further methodological advances and deepen our understanding of the spatial organization of molecular programs and cellular interactions within tissues.

## 4. Methods

### Benchmarked methods

We sought to cover methods for spatial multi-omics integration available up to June 2026. Descriptions of the included models are provided below.

**spaMultiVAE**^10^ jointly models spatial and non-spatial variation using a variational autoencoder with Gaussian-process and standard Gaussian latent priors. Separate decoders reconstruct RNA and protein counts using omics-specific likelihoods.

**SMOPCA**^16^ uses probabilistic factor analysis with shared latent factors and omics-specific loadings. A spatial Gaussian prior with a Matérn covariance kernel links the latent factors across observations.

**SpatialGlue**^8^ encodes spatial and feature-similarity graphs, then combines representations through within-omics and between-omics attention.

**COSMOS**^14^ learns omics-specific graph representations from a shared spatial graph and combines them through weighted nearest neighbors, with contrastive learning and spatial regularization.

**SSGATE**^13^ uses omics-specific graph attention autoencoders and a joint reconstruction and self-supervised objective to learn an integrated representation.

**PRAGA**^15^ combines adaptive feature graphs with spatial adjacency to learn shared representations without a prescribed number of training clusters. Training uses reconstruction and homogeneity losses, with prototype-based contrastive learning added when prototype updates begin.

**MultiGATE**^19^ models cross-omics feature relationships and spatial observation relationships using a two-level graph attention architecture.

**soFusion**^17^ combines spatial graph encoding, attention, and cross-omics contrastive learning, with omics-specific likelihood models for reconstruction.

**SpaBalance**^18^ combines graph encoders and cross-omics attention with gradient coordination and dual learning to balance shared and omics-specific information.

**PRESENT**^23^ uses graph attention and Bayesian neural encoders with contrastive cross-omics alignment and omics-specific decoders.

**SpaMV**^24^ uses dual graph attention encoders and independence constraints to separate shared from omics-specific latent representations.

**MISO**^9^ learns omics-specific features using multilayer perceptrons and combines individual embeddings with their pairwise outer products. For a fair comparison, only omics measurements and spatial information were provided as inputs to all methods; the histology image module in MISO was therefore not enabled.

**SpaFusion**^20^ combines motif-based spatial graphs, graph autoencoders, and Transformers to fuse local and global information through consensus learning.

**SpaMICS**^21^ combines graph encoding with consistent and omics-specific self-expression matrices to learn shared and complementary subspaces.

**SpatialCOC**^22^ first reconstructs omics-specific continuous spatial profiles and then applies cross-omics correction using autoencoders and a canonical correlation layer.

### Implementation settings

We configured model parameters according to the following three principles.

#### Number of spatial domains

For k-means, GMM and spectral clustering, the target number of clusters was set to the number of reference classes. For Leiden, we evaluated 20 candidate resolution values ranging from

0.1 to 2.0 in increments of 0.1 and selected the one producing a number of clusters closest to the reference. When multiple values were equally close, the lower resolution was chosen.

#### Data-dependent parameters

Input data were subjected to consistent preprocessing protocols according to their respective data types, followed by method-specific adaptations to accommodate the required features, count matrices, or dimensionality-reduced representations. Spatial graphs were constructed using method-specific rules.

#### Network architecture and training parameters

Model architectures, optimization settings, and training procedures followed the officially recommended configurations. Results associated with failed model execution, non-finite outputs, or unevaluable predictions were recorded as “No result”. Configurations outside the applicability scope of a given method were recorded as “Outside scope”. Importantly, missing values were neither replaced with zeros nor assigned the worst possible ranks.

The specific implementation of our proposed Spatial-OEC is described below.

**Spatial-OEC** retained up to the first eight principal components (PCs) or latent semantic indexing (LSI) components per omics. We standardized each component using its population standard deviation and weighted each omics by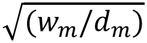, where *d*_*m*_ denotes the number of retained components for modality *m* and *w*_*m*_ was 0.75 for RNA and 0.25 for the other omics. The weighted features were then concatenated to construct an observation-level representation. A Delaunay graph was constructed based on spatial coordinates; edges longer than the 99th-percentile distance were removed based on their Euclidean distances. For each observation, we then calculated the mean feature representations of neighbors at 1–5 hops. The original and the five neighborhood representations were weighted by 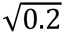 and 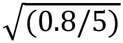, respectively, and concatenated to form the final representation for downstream clustering.

### Benchmarked datasets

We benchmarked 15 spatial multi-omics integration methods on 23 datasets covering RNA–protein, RNA–chromatin accessibility, RNA–metabolite, and RNA–histone modification measurements.

#### (1) Spatial transcriptomic and proteomic datasets

**S01**. This DBiT-seq dataset^28^ comprises spatial transcriptomic and proteomic profiles measured in an E10 mouse embryo tissue section containing 1785 spots.

**S02–S03**. The spatial CITE-seq study^4^ provided spatial transcriptomic and proteomic profiles from human skin and tonsil tissues, containing 1230 spots for S02 and 2491 spots for S03.

**S04–S06**. The SPOTS study^3^ provided transcriptomic and proteomic profiles from a mouse mammary tumor (S04) and two mouse spleen samples (S05 and S06), containing 1973, 2568, and 2767 spots, respectively.

**S07–S10**. These Stereo-CITE-seq datasets^40^ comprise four mouse thymus sections from the study, with 4147– 4572 spots per section. The data were provided through SpatialGlue^8^ and are associated with the original Stereo-CITE-seq project.

**S11**. This 10x Visium dataset comprises spatial transcriptomic and proteomic profiles measured in a formalin-fixed, paraffin-embedded (FFPE) human breast cancer section with 4168 spots. It was generated using the Visium CytAssist Spatial Gene and Protein Expression platform and released by 10x Genomics.

**S12, S13, S15, and S16**. These Visium CytAssist datasets comprise the A1 and D1 sections of human lymph node (S12 and S13) and human tonsil (S15 and S16). The lymph node sections were described in SpatialGlue, and the tonsil sections were obtained through SpaMosaic^41^. Each section is accompanied by anatomical reference annotations.

**S14 and S17**. The SpaMosaic provided an additional Visium CytAssist section from human lymph node (S14) and human tonsil (S17). Both sections are accompanied by anatomical reference annotations.

**S18**. This dataset, provided by Bruker Spatial Biology, comprises spatial transcriptomic and proteomic profiles measured in a human breast FFPE tissue section using the CosMx Spatial Molecular Imager (SMI) platform^42^. The section contains 147,506 cells, providing a large-scale benchmark for assessing computational scalability.

**S19**. This Xenium dataset from 10x Genomics comprises spatial transcriptomic and proteomic profiles obtained from human clear cell renal cell carcinoma tissue. We analyzed 653,918 cells, providing a large-scale benchmark for assessing computational scalability. Expert histopathological annotations of the H&E image provided spatial domain reference labels for eight tissue region classes across the section.

**S20**. This Xenium dataset from 10x Genomics comprises spatial transcriptomic and proteomic profiles measured in a human renal cell carcinoma tissue section. We analyzed 366,245 cells, providing a large-scale benchmark for assessing computational scalability. The accompanying pathology annotations provide additional context for interpreting tissue structure. Expert histopathological annotations of the H&E image provided spatial domain reference labels for six tissue region classes across the section.

#### (2) Spatial transcriptomic and chromatin accessibility datasets

**S21–S28**. The MISAR-seq study^5^ provided eight mouse brain slices spanning embryonic days E11.0, E13.5, E15.5, and E18.5, each containing 1249–2248 spots. The eight sections comprise four sections with spatial domain annotations (S21–S24) and four sections without annotations (S25–S28).

**S29–S31**. The spatial ATAC–RNA-seq study^2^ provided spatial transcriptomic and chromatin-accessibility measurements in P22 mouse brain (S29), E13 mouse embryo (S30), and human hippocampus (S31) tissue sections, comprising 9193, 2066, and 2448 spots, respectively. All three slices are accompanied by spatial domain annotations.

**S32**. The SuperFocus study^43^ provides cell-resolution spatial transcriptomic and chromatin-accessibility profiles computationally predicted from a human hippocampal section with spatial measurements generated in a previous study^2^. The slice contains 49,372 cells, providing a large-scale benchmark for assessing computational scalability. Spatial domains were manually annotated according to the SuperFocus study, with valid annotations for 39,986 cells.

#### (3) Spatial transcriptomic and metabolomic datasets

**S33–S35**. This dataset^29^ comprises spatial transcriptomic and metabolomic profiles measured in three mouse brain sections using Visium and MALDI mass-spectrometry imaging. Sections A1 (S33), B1 (S34), and C1 (S35) contain 2371, 2749, and 2634 spots, respectively. Each section is accompanied by anatomical reference annotations.

**S36**. This dataset^44^ comprises a human clear cell renal cell carcinoma tissue section with 2926 observations. The dataset was obtained through SpaMV.

#### (4) Spatial transcriptomic and histone modification datasets

**S37–S39**. The spatial CUT&Tag–RNA-seq study^2^ generated spatial transcriptomic and histone modification profiles from three P22 mouse brain sections, targeting H3K27ac (S37), H3K27me3 (S38), and H3K4me3 (S39), respectively. These slices contain 9369, 9750, and 9546 spots, respectively.

### Preprocessing

Omics were quality controlled separately, and only observations passing quality control across all omics were retained. Integrated and single-omics workflows used this same observation set. For RNA count data, the standard preprocessing workflow consisted of selecting highly variable genes from raw counts, followed by library-size normalization to 10,000, log1p transformation, scaling, and PCA. Protein data used observation-wise Seurat-style centered log-ratio transformation (CLR), including zero-count features in the normalization denominator^45^. ATAC counts used TF-IDF and LSI. Source-normalized and predicted inputs retained their supplied scales before their applicable transformations. For S33**–**S35, RNA and metabolite preprocessing retained up to 2000 and 200 features, respectively; metabolites used feature-wise Seurat-style CLR across observations^29^.

Three preprocessing strategies were considered to assess sensitivity to feature selection: HVGs, SVGs, and None. For RNA data, the top 3000 highly variable genes were identified using Seurat v3^46^ implemented in Scanpy^47^, and 3000 spatially variable genes were identified using SPARK-X^48^, respectively, whereas the None strategy retained all quality-controlled genes. For protein data, all quality-controlled features were retained. For ATAC data, the HVG and SVG strategies each retained 50,000 peaks, whereas the “None” strategy retained all quality-controlled peaks.

### Evaluation metrics

#### Cluster agreement

ARI^30^, AMI^49^, and NMI were used to evaluate clustering agreement. Observations with missing, empty, and designated invalid annotations were excluded before computing cluster agreement metrics.

**ARI** measures the agreement between domain annotations *D=* {*D*_1_,*D*_2_,…,*D*_*K*_} and predicted domain clusters *C=* {*C*_1_,*C*_2_,…,*C*_*K′*_} based on pairwise cluster assignments. *D*_*k*_ denotes the observation set of the annotated domain *k*, where *k ∈* {1,2,…*K*} and *K* denotes the domain number in annotation. *C*_*k′*_ denotes the observation set of predicted clusters *k*^*′*^, where *k*^*′*^*∈* {1,2,…*K*^*′*^} and *K*^*′*^ denotes the cluster number. Let *N* denote the number of observations, *a* denote the number of observation pairs assigned to the same cluster in both partitions, and *b* and *p* denote the numbers of pairs assigned to the same cluster in the reference and predicted partitions, respectively. The ARI is then defined as follows:

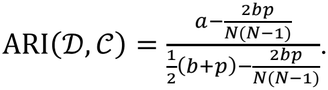

**AMI** measures mutual information after correction for chance, which is defined as follows:

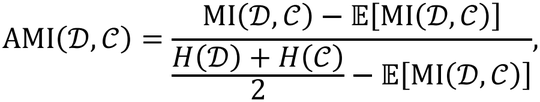

where MI(*D,C*) denotes the mutual information between *D* and *C*, computed as follows:

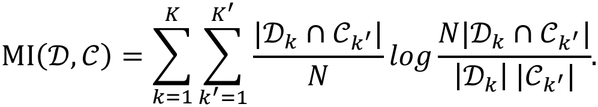

The H(*D*) and H(*C*) denote the entropies of the domain annotation and predicted domain cluster, respectively, which are computed as follows:

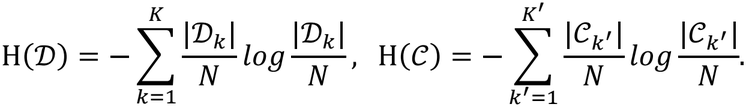

The 𝔼[MI(*D,C*)] denotes the expected mutual information under the fixed-marginal chance expectation.

**NMI** normalizes mutual information by the mean entropy of the two partitions, which is computed as follows:

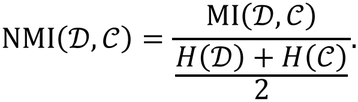

#### Spatial continuity

We used PAS, ASW, and connectedness to evaluate the spatial continuity of the models. For simplicity, we use *K* to denote the number of clusters in subsequent formulas that do not distinguish between annotated domains and predicted clusters, such as the Connectedness.

**PAS** quantifies local spatial label heterogeneity. For each observation *i* with predicted domain label *c*_*i*_, the set of its 10 directed nearest neighbors is denoted by *N*_i_. An observation is deemed as abnormal if strictly more than half of its neighbors have a different predicted domain label. PAS is then calculated as the proportion of abnormal observations among all observations *N*, which is defined as follows:

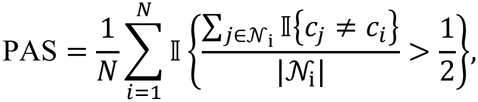

where the I{.} is the indicator function, equal to 1 when the condition holds and 0 otherwise.

**ASW**^50^ measures separation of predicted domain clusters in physical space and is formally defined as follows:

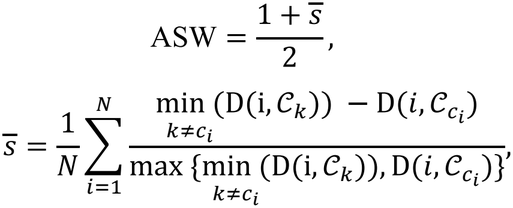

where D(i,*C*_*k*_) is the mean Euclidean distance from the observation *i* to other observations in cluster *C*_*k*_.

**Connectedness** measures the spatial coherence of predicted clusters. A symmetric union of 6-nearest-neighbor graphs was constructed, and for each predicted cluster *k*, the fraction of observations in its largest connected component was calculated. These fractions were then averaged equally across *K* clusters. The computational procedure is as follows:

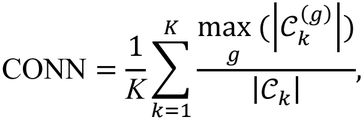

where *C*_*k*_ is the observation set of predicted clusters *k*, and 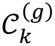 denotes its *g*-th connected component.

#### Marker score

Following SDMBench^11^, five markers for each predicted spatial domain were selected from all quality-controlled genes to calculate Moran’s *I* and Geary’s *C*.

**Moran’s *I***^51^ measures the spatial covariance of the expression for each selected gene, which is defined as follows:

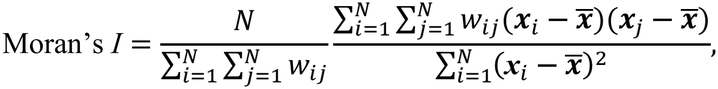

where ***x***_*i*_ denotes the expression of the selected gene at observation *i*, and 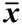denotes its mean expression across all observations. The matrix *W =*(*w*_*ij*_) is obtained by taking the symmetric union of unweighted 6-nearest-neighbor edges and subsequently applying row normalization.

**Geary’s *C***^52^ measures spatial differences between neighboring observations and is formally defined as follows:

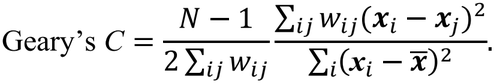

**Cluster geometry**. Silhouette score, Davies–Bouldin index, and Calinski–Harabasz index were utilized to assess cluster geometry.

The silhouette score measures how well the predicted spatial domains are separated in the representation learned by each integration method. It is calculated by averaging the per-observation silhouette coefficients obtained from the predicted domain labels and Euclidean distances in representation space, retaining the original scale of −1 to 1.

**Davies–Bouldin index**^53^ measures cluster separation by assessing the ratio of combined within-cluster dispersion to between-centroid distance for each pair of clusters, which is calculated below:

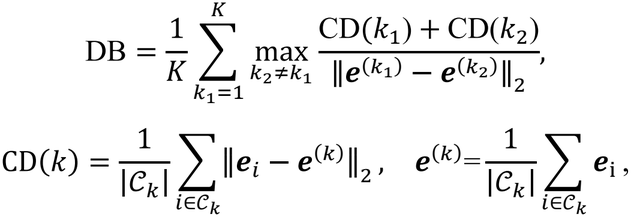

where CD(*k*_1_) denotes mean within-cluster Euclidean distance to the centroid for cluster *k*_1_, and ***e***_*i*_ denotes the spatial multi-omics representation of the observation *i* learned by each integration method.

**Calinski–Harabasz index**^54^ measures the ratio of between-cluster to within-cluster squared dispersion, adjusted by their degrees of freedom, and is calculated as follows:

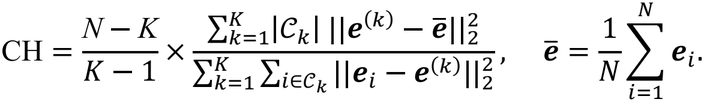

### The overall model performance

For annotated slices, we assessed overall model performance using seven metrics across three categories: clustering agreement (AMI and ARI), spatial continuity (PAS, ASW, and connectedness), and marker score (Moran’s *I* and Geary’s *C*). Specifically, within each category, we first calculated the average rank of each method across the corresponding metrics and then computed a weighted aggregate rank, assigning weights of 2/7, 3/7, and 2/7 to the three categories, respectively. For unannotated slices, we replaced clustering agreement with clustering geometry and excluded ASW, because ASW and the silhouette coefficient capture similar aspects of clustering structure. The remaining ranking procedure was kept unchanged.

### Integration gains over single-omics references

In Fig. 3b, integration gains are quantified by comparing multi-omics integration score (i.e., ARI) with the corresponding single-omics score obtained using GraphST, STAGATE, and SEDR on M1 and M2 omics. The definition is as follows:

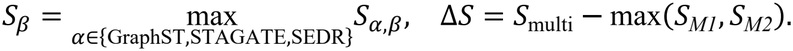

where α indexes the reference algorithm, *β* denotes the omics layer, and *S*_*multi*_ is the integrated score. We selected the strongest eligible reference within each layer. Specifically, *β∈* {*M*1, *M*2}, where *M*1 represents the transcriptomics and *M*2 denotes the second omics.

For each annotated slice, we calculated integration gain as the integrated score minus the higher of the two omics-specific reference scores. Exact ties were resolved by RNA before the second omics, then by the order GraphST, STAGATE, and SEDR.

For each of the 19 unannotated slices, we evaluated integration gains at five slice-specific target cluster counts (*K*) (Supplementary Note 6).

### Technology composition and weighting

In Fig. 3c, the 16 annotated slices corresponded to distinct tissue sections from four technologies: Visium CytAssist (six), spatial ATAC–RNA-seq (three), MISAR-seq (four), and Visium with MALDI-MSI (three).

For each method *m*, we first averaged slice-level ARI gains across eligible runs within each technology and then averaged the technology-specific means with equal weight. Specifically, Tech_*m*_ is the set of technologies contributing at least one eligible annotated slice, and *D*_*m*,*t*_ is its eligible slice set within technology *t*. Technology weighting is

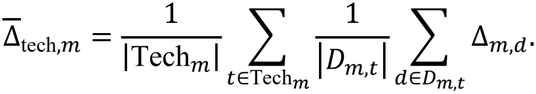

### Across-seed stability

In Fig. 3f, for a fixed method, dataset, and clustering seed, across-seed stability is quantified as the median partition ARI between each training seed and at least two other valid training seeds. Each seed pair contributed to the stability estimates of both participating seeds. For large real-world datasets, stability is instead summarized using the median and interquartile range across all 10 unordered pairs of five training seeds.

The across-seed stability is calculated as follows:

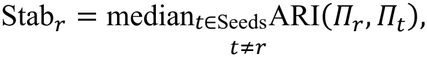

where *Π*_*r*_ denotes the predicted partition, and Seeds is the set of valid training seeds containing seed *r*.

### Robustness assessment of controlled perturbations

In Fig. 4, we evaluated four perturbation strategies—count thinning, entry dropout, background replacement, and multiplicative noise—using human lymph node section A1 (S12), comprising 3478 observations across 10 spatial domains. Within each realization, random draws were coupled across perturbation levels using random number streams derived from a master seed of 42. RNA feature selection, scaling statistics, and separate 30-component PCA models were fitted on the unperturbed input and subsequently held fixed across perturbation conditions. The RNA-marker expression reference was also kept unperturbed.

In Fig. 4b, for the ARI value E along each perturbation path, actual doses 0 *= d*_0_ < *d*_1_ < ⋯ < *d*_5_ and technical realization *ω*, we calculated the clean-relative change Δ*E*_*ω*_(*d*_*l*_) *= E*_*ω*_(*d*_*l*_) − *E*_clean_, with Δ*E*_*ω*_(*d*_0_) *=* 0. Along RNA-only, protein-only, and equal-dose joint paths, the signed range-normalized trapezoidal integral

*J*_*ω*_ is:

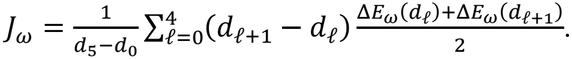

Notably, same-dose omics contrasts subtracted protein-only from RNA-only ΔARI within matched realizations; positive values indicated higher ARI under RNA-only perturbation. In Supplementary Fig. 8, unequal-dose contrasts were ARI (RNA *= d*_high_, protein *= d*_low_) − ARI (RNA *= d*_low_, protein *= d*_high_), for positive doses *d*_low_ < *d*_high_. The overall unequal-dose summary used all 10 dose-pair medians. The single-omics overview instead summarized five dose-specific median changes.

More details about the controlled perturbation generation and analysis can be found in Supplementary Note 2.

### Computational scalability

In Fig. 5, the computational scalability was assessed using paired RNA–protein simulations at 10 dataset sizes ranging from 900 to 57,600 observations, generated from a shared five-domain spatial template. A single dataset was evaluated at each size using five independent training seeds. Large-scale evaluation was additionally performed on the 4 real datasets described above, which ranged from 49,372 to 653,918 observations. The largest supported size among those tested was used to characterize the scalability achieved under the specified computational budgets and hardware constraints.

Runtime measurements covered representation construction, including graph construction, model fitting, representation extraction, and CUDA synchronization, while excluding shared preprocessing, GPU waiting time, clustering, and downstream evaluation. Peak CPU memory was defined as the maximum sampled sum of resident set sizes (RSS) across the main process and its child processes. Peak GPU memory was defined as the memory allocated by PyTorch^55^ on the target device in the main process. GPU memory was not measured for CPU-only runs. Successful finite measurements were summarized separately from execution outcomes, and no surrogate costs were assigned to failed runs.

Details about computational scalability are provided in Supplementary Note 3.

### Multidimensional profiles and global score

In Fig. 6, we summarized five evaluation dimensions—quality, perturbation robustness, integration gain, scalability, and usability—as module scores on a common 0–1 scale, with higher values indicating better performance. The evaluation roster comprised 15 multimodal integration methods, excluding single-omics reference methods and Spatial-OEC. Each module was normalized independently within its eligible method cohort, and only methods with available scores for all five modules were retained for the overall comparison. Rank-based and rubric-based scores were mapped using fixed domains, whereas robustness and integration gain metrics were normalized using empirical min–max scaling, with constant-valued metrics assigned a score of 0.5.

Quality (*S*_quality_) was calculated by rescaling the seven-metric rank score within its 13-method evaluation domain. Robustness (*S*_robustness_) was calculated as the mean of four separately normalized median joint-path ARI integrals, using the 13 methods with complete mechanism-specific endpoints. Integration gain (*S*_gain_) was calculated as the mean of technology-weighted annotated ARI gains and dataset-median gains in geometry, continuity, and stability, with each component normalized separately within the 15-method module cohort. The number of supporting datasets or technologies could vary across methods. Scalability (*S*_scalability_) was calculated as the mean of favorable direction ranks for four endpoints: runtime, CPU memory, GPU memory at 8100 observations, and maximum supported dataset size. This module included the 12 methods with complete measurements for all four endpoints. CPU-only MultiGATE and SMOPCA, as well as SSGATE CPU measurements that were not directly comparable, were excluded from this cohort. Motivated by the inclusion of usability in the previous benchmark^56^, we included usability in our evaluation. We independently defined the assessment criteria and scoring rules for the present benchmark. Usability (*S*_usability_) was calculated by rescaling the equally weighted mean of four rubric scores, each rated on a 1–5 scale, to the 0–1 range.

For methods with valid scores available for all five modules, the “Global” is defined as follows:

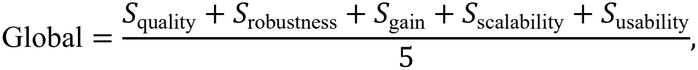

Where *S*_*_ denotes the model’s score for the corresponding dimension. Further details on the global score are provided in Supplementary Note 4.

### Consistent spatial domain identification principle

In Fig. 7, we performed consistent spatial domain identification to assess the local results of all integration methods on human lymph node section A1 (S12, RNA–protein) and the P22 mouse brain (S29, RNA–ATAC). SpaFusion in S12 and SSGATE in S29 were selected after evaluation as illustrative cases. Within each section, RNA-only and second-omics references were selected separately by seed-median ARI and held fixed across integration methods.

Resolved observations were classified into four outcome categories: rescued, when only the integrated consensus prediction agreed with the annotation; lost, when at least one single-omics reference agreed with the annotation but the integrated representation did not; retained, when both the integrated representation and at least one single-omics reference agreed with the annotation; and no agreement, when none of the representations agreed with the annotation. Any observation for which a prediction lacked a supported consensus assignment was classified as “no consensus”. Proportions for each outcome were calculated at both the section and regional levels using all annotated observations, including those classified as “no consensus”, as the denominator. The net local outcome was defined as the rescued proportion minus the lost proportion and reported in percentage points. This measure captures observation-level agreement patterns and should not be interpreted as a decomposition of the whole-section ARI gain.

Details of consensus construction and local annotation-agreement analysis are provided in Supplementary Note 5.

## Computational resources

Computations used an Intel Xeon Platinum 8352Y CPU (2.20 GHz, 96 MB L3 cache, 32 CPU cores), 503 GB of memory, and an NVIDIA GeForce RTX 3090 GPU (24 GB). Models were trained in software environments satisfying the requirements of their respective official implementations. Numerical analysis and data handling used NumPy^57^, SciPy^58^, and pandas^59^, and figures were generated with Matplotlib^60^.

## Data availability

The spatial multi-omics datasets analyzed in this study are publicly available. The DBiT-seq mouse embryo data are available from the Gene Expression Omnibus (GEO) under accession GSE137986, the spatial CITE-seq human skin and tonsil data under GSE213264, and the SPOTS mouse mammary tumor and spleen data under GSE198353. The Stereo-CITE-seq mouse thymus data are available from STOmicsDB under accession STT0000094. Visium CytAssist gene and protein expression data and accompanying histology images for human lymph node sections A1 and D1 and human tonsil sections A1 and D1 are available from GEO under accession GSE263617. Data for the additional human lymph node and tonsil sections profiled in the SpaMosaic study are available from Zenodo at https://doi.org/10.5281/zenodo.18946723. The Visium CytAssist human breast cancer dataset is available from 10x Genomics at https://www.10xgenomics.com/datasets/gene-and-protein-expression-library-of-human-breast-cancer-cytassist-ffpe-2-standard. The CosMx human breast multi-omic dataset is available from Bruker Spatial Biology at https://brukerspatialbiology.com/products/cosmx-spatial-molecular-imager/ffpe-dataset/cosmx-human-multiomic-breast-dataset/. The Xenium human clear cell renal cell carcinoma dataset is available from 10x Genomics at https://www.10xgenomics.com/datasets/xenium-protein-ffpe-human-renal-ccrcc, and the Xenium human renal cell carcinoma dataset at https://www.10xgenomics.com/datasets/xenium-protein-ffpe-human-renal-carcinoma. The MISAR-seq embryonic mouse brain data are available from the National Omics Data Encyclopedia under accession OEP003285. GEO accession GSE205055 provides the spatial ATAC–RNA-seq data for mouse brain, mouse embryo, and human hippocampus, as well as the spatial CUT&Tag–RNA-seq data for mouse brain. The paired cell-level gene expression and chromatin accessibility profiles predicted by SuperFocus for the human hippocampus are available from Zenodo at https://doi.org/10.5281/zenodo.18340780. The mouse brain spatial transcriptomics and metabolomics dataset is available from Mendeley Data at https://doi.org/10.17632/w7nw4km7xd.1. The human clear cell renal cell carcinoma spatial transcriptomics and metabolomics dataset is available from Figshare at https://doi.org/10.6084/m9.figshare.24599295.

## Code availability

The code developed for this study will be made publicly available on GitHub upon acceptance of the manuscript.

## Author contributions

Z.L., Z.W., Z.Y., and R.G. conceived and supervised the study, secured funding, and provided analytical guidance. G.X. implemented the algorithm with assistance from Y. Liu, Y. Li, and C.W. Y. Liu and C.W. performed the main analyses with support from G.X. C.W. generated the figures with input from G.X. W.W., S.L., J.Q., Y.H., K.Z., J.L., Z.W., Z.Y., and R.G. provided suggestions on model design. Z.W., Z.Y., R.G., G.X., Y. Liu, J.G., and C.W. wrote the manuscript with input from all authors. C.W. and Y.Z. annotated, and Z.L. reviewed and validated the spatial domain annotations of the human HPC section (S32). All authors reviewed and approved the final version of the manuscript.

## Acknowledgments

Our work is supported by National Key R&D Program of China (grant no. 2023YFF1204800 (Z.Y.)), National Natural Science Foundation of China (grant nos. 32470706 (Z.Y.), 62303119 (Z.Y.), and 62172187 (R. G.)), the Computational Biology Program (grant no. 25JS2850200 (Z.Y.)) of Science and Technology Commission of Shanghai Municipality (STCSM), Chenguang Program of Shanghai Education Development Foundation and Shanghai Municipal Education Commission (grant no. 22CGA02 (Z.Y.)), Fund of Fudan University and Cao’ejiang Basic Research (grant no. 24FCA10 (Z.Y.)), Shanghai Science and Technology Committee Rising-Star Program (grant no. 26QM1401900 (Z. W.)), and Noncommunicable Chronic Diseases-National Science and Technology Major Project (grant no. 2024ZD0533100/2024ZD053310 (Z.L.)).

## Competing interests

The authors declare no competing interests.

## Inclusion and ethics

Not relevant.

## Figure legends

**Supplementary Fig. 1** | **Integration quality rankings across omics combinations**. Overall rank scores are shown for the same 10 methods in RNA–protein (6 slices), RNA–ATAC (7 slices) and RNA–metabolite (3 slices) data. Rows are ordered by the pooled score across all 16 slices (lower is better).

**Supplementary Fig. 2** | **Integration gains and sensitivity to reference selection and agreement metric. a**. ARI gains over each reference. **b**. ARI for 15 integration methods on 16 slices. Strips show RNA-only and second-omics-only (M2-only) reference scores. **c**. NMI, displayed as in b. **d**. NMI gains over each reference and the higher of the two. Scores are medians across at least three of 5 training seeds. For each slice and metric, the reference is the highest-scoring eligible method among GraphST, STAGATE, and SEDR for that omics. **e**. Agreement between the signs of ARI and NMI gains, each calculated against its best eligible reference. Stacked bars show the proportions of slices in each sign category. n denotes the number of slices evaluable for both metrics for each method. **f**. Change in the best single-omics reference score after omitting GraphST, STAGATE, or SEDR from both modality-specific candidate pools. Changes are calculated as the reselected score minus the full-pool score. Points denote individual slices. Central marks, thick bars, and thin lines show medians, interquartile ranges, and observed ranges, respectively. All 96 omission comparisons retained eligible references. For each slice and metric, the highest-scoring eligible candidate was selected within each modality. Gain is the integrated score minus the indicated reference score. ×, outside the method’s scope. –, no eligible result. ARI, adjusted Rand index. NMI, normalized mutual information.

**Supplementary Fig. 3** | **Technology-specific integration gains and sensitivity to aggregation. a**. Task-level ARI (blue) and NMI (orange) gains over the better single-omics reference. Diamonds denote within-technology medians and blanks indicate no eligible comparison. **b**. Change in the equal-technology mean ARI gain after omitting one technology, relative to the mean across all technologies supported by that method. ×, outside the method’s supported set. –, no technology remains after omission. Endpoints are medians of at least three valid seeds. References were selected within each omics from GraphST, STAGATE, and SEDR.

**Supplementary Fig. 4** | **Sensitivity of integration gains to the target cluster count on unannotated slices. a–c**. Change in median integration gain for (**a**) cluster geometry, (**b**) spatial continuity, and (**c**) across-seed partition stability across 19 unannotated slices. Stability was measured by the ARI between partitions from different training seeds at the same target cluster number (*K*). Each of 5 positions in the dataset-specific *K* grid was omitted in turn. For each omission, component scores were averaged across the 4 retained values before the best eligible single-omics reference was reselected within each omics. Gain was calculated relative to the higher of the two reference scores. Each point shows the median gain across a method’s supported slices after omission minus its median gain on the full 5-count grid. Lines span the 5 omission estimates. A dagger indicates a change in the sign of the median gain. The gap separates nine methods with results on all 19 slices from 6 with partial coverage.

**Supplementary Fig. 5** | **Validity of the perturbation comparisons**. RNA and protein count retention, zero fraction, and relative matrix change, defined as the Frobenius norm of perturbed-minus-clean counts divided by the clean norm. Lines and shading show median and IQR across 5 realizations with a shared clean input.

**Supplementary Fig. 6** | **Quality metric distributions under equal-strength joint perturbations**. Cluster agreement, spatial continuity, and marker score for human lymph node section S12. Each point is the median across valid technical realizations for one of 20 equal-strength joint conditions (4 mechanisms and 5 positive strengths). Boxes show median and IQR across conditions, with 1.5-IQR whiskers. Arrows indicate favorable directions. Min/Max labels give fixed reporting ranges. Conn., connectedness.

**Supplementary Fig. 7** | **Paired effects of RNA-only and protein-only perturbations on cluster agreement**. Within-realization ARI under RNA-only minus protein-only perturbation for each method, mechanism, and positive strength. Circle color shows the median signed difference, area its magnitude, and heatmaps the interquartile range. Positive values favor RNA-only perturbation. Estimates require at least three matched pairs. Of 280 entries, 274 have 5 pairs and 6 have none (crosses). The comparison uses 14 methods on S12. Strength measures are removed count fraction, entry-dropout probability, background-replacement fraction, and multiplier coefficient of variation (CV).

**Supplementary Fig. 8** | **Paired responses to unequal perturbation strengths. a**. Within-realization ARI difference for high RNA and low protein minus low RNA and high protein. Cells show the median across valid pairs for each of 10 pairs of distinct positive strengths per mechanism. Positive values favor the high-RNA configuration. At least three of 5 pairs are required. Open triangles indicate 4 valid pairs, all other colored cells represent 5 valid pairs, and crosses indicate insufficient support. **b**. Paired ARI difference for high RNA and low protein minus low RNA and high protein. Points and intervals show median and IQR across 10 strength-pair medians, each requiring at least three matched realizations. Outlined boxes indicate incomplete support, with fractions giving the number of valid strength pairs out of 10. Same-strength contrasts are shown in Supplementary Fig. 7.

**Supplementary Fig. 9** | **Sensitivity to preprocessing approaches. a**. Mean paired ARI differences from None, calculated within seed, averaged within dataset and then equally across slices. Intervals show the 25th to 75th percentiles of slice-level differences. **b**. Range of seed-mean ARIs across the three approaches per method–dataset pair. Symbols indicate omics combinations and plus signs show method means. **c**. Mean ARI by approach. Outlined circles mark the highest unrounded mean per row. The comparison uses 12 methods, 13 slices with spatial domain annotations, and 5 matched seeds. HVG and SVG select highly and spatially variable RNA genes, respectively, and share selected ATAC peaks where applicable. None retains all quality-controlled genes and peaks.

**Supplementary Fig. 10** | **Effects of preprocessing on spatial domain evaluation. a**. Slice-level paired ARI differences for HVG and SVG versus None, averaged across matched seeds. Positive differences favor feature selection. **b**. Change in the seven-metric rank score from None after equally weighting section-level seed means. Negative differences indicate better ranks. **c**. ARI and AMI against spatial-domain annotations. **d**. PAS as a proportion, spatial ASW rescaled to [0, 1], and connectedness. **e**. Moran’s *I* and Geary’s *C* for selected RNA markers. For the 12 methods on 13 sections, cells in **c–e** show 5-seed means in HVG, SVG, and None column order. HVG and SVG share the selected ATAC peaks. None retains all quality-controlled peaks. Protein features are fixed.

**Supplementary Fig. 11** | **Sensitivity of cluster agreement to clustering backend. a**. Mean annotation ARI, with equal weight across slices after averaging matched seeds. **b**. Mean of within-section ranks across the 13 sections. Lines connect alternative backends to k-means. Rank 1 is best. **c**. Median within-dataset Kendall’s τ_*b*_ ^61^ of ARI-based method ranks for each backend pair. **d**. Leiden versus k-means. **e**. GMM versus k-means. **f**. Spectral clustering versus k-means. All backends use the same fitted representations for 13 methods on 13 slices with spatial domain annotation. In **d**–**f**, points show dataset-level ARI differences averaged across the 5 matched seed pairs, and box plots summarize these differences across slices. Positive values favor the comparison backend. Adjacent strips show proportions with higher or lower ARI than k-means. Leiden partitions are retained when the attained count differs from target *K*.

**Supplementary Fig. 12** | **Peak CPU memory across simulated dataset sizes**. Maximum sampled sum of resident set sizes across the main process and its descendants during representation construction. Points and bands show median and interquartile range across successful runs with measurements (5 seeds planned). Both axes are logarithmic, and gaps denote missing measurements. SSGATE memory was excluded because forked PhenoGraph workers share pages counted repeatedly. Its 50 successful runs remain in the outcome records.

**Supplementary Fig. 13** | **Reference agreement and partition stability in the human hippocampus**. At *K* = 10, upper matrices show the ARI between all 10 pairs of 5 runs for each method on human hippocampus slice (S32). Lower plots show each run’s ARI against annotations for the 39,986 cells with known labels.

**Supplementary Fig. 14** | **Histopathological annotation and spatial clustering in renal cell carcinoma. a**. S20 · Histopathological annotation. Registered H&E image with expert-drawn boundaries (left) and cell-level annotations of six histopathological regions (right). The boxed ROI contains 140,290 cells and is enlarged below. Scale bars, 2 mm (top) and 500 µm (bottom). **b**. S20 · Predicted spatial domains. Cell-level predictions from COSMOS, MISO, and Spatial-OEC (training seed 0). Top, whole section. Bottom, same ROI as in **a**. Colors and numbers identify clusters within each method. Values above the maps show ARI against the reference annotation. **c**. Reference and seed-pair ARI in RCC. Left, ARI against the histopathological annotations for 5 training runs per method. Right, ARI between predicted partitions for 10 dependent seed pairs per method. Diamonds indicate medians and horizontal lines indicate interquartile ranges. Both comparisons use all 366,245 cells at *K* = 6. **d**. S20 · Seed-pair and reference ARI. Lower-triangular heatmaps show partition ARI for the 10 unordered pairs of training seeds 0–4 per method. Pairs share training runs. In **b** and **d**, k-means used *K* = 6 and clustering seed 0. ARI was calculated on all 366,245 quality-controlled cells. RCC, renal cell carcinoma.

**Supplementary Fig. 15** | **Histopathological annotations and predicted spatial domains in clear cell renal cell carcinoma**. H&E image with expert-drawn boundaries (left), cell-level histopathological annotations (center) and Spatial-OEC predictions at *K* = 8 (right, training seed 0). The boxed ROI is enlarged below in all three columns. The ARI above the prediction map measures agreement with the reference annotation across all 653,918 cells. H&E scale bars, 2 mm (top) and 500 µm (bottom). ccRCC, clear cell renal cell carcinoma. *K*, number of clusters.

**Supplementary Fig. 16** | **Breast spatial partitions across cluster counts. a**. Spatial distribution of RNA total counts and summed antibody intensities. Both modalities are shown for the full S18 breast dataset (147,506 cells) and a selected region (17,684 cells), using ln(1 + value) color scales with omics-specific limits defined by the 1st and 99th percentiles of raw values across the full dataset. Values outside these limits are shown in the endpoint colors. **b**. Clustering across *K* in unannotated breast tissue. Left, Silhouette score for 5 training runs per method and *K*. Right, ARI between predicted partitions for 10 dependent seed pairs per method at each *K*. Points and lines show medians, and shaded bands show interquartile ranges. **c**. Spatial partitions predicted by COSMOS, MISO, and Spatial-OEC at *K* = 14, 18, 23, 28, and 35, using training and k-means seed 0. Full-section and cropped views retain the same spatial coordinate system and aspect ratio. Rectangles indicate the cropped region, and cluster colors are defined separately for each method and *K*.

**Supplementary Fig. 17** | **Comparison-specific coverage across integration methods**. Entries show supported units *n* out of *N* for 15 methods. Teal indicates that the support rule is met, ochre incomplete support, and a gray dash exclusion from the comparison cohort.

## Notes

### Competing Interest Statement

The authors have declared no competing interest.

