## Supplementary Information for "Benchmarking computational methods for spatial multi-omics integration"

#### Contents



**Figures** ... **1**

- Supplementary Figure 1 ... 1
- Supplementary Figure 2 ... 2
- Supplementary Figure 3 ... 3
- Supplementary Figure 4 ... 4
- Supplementary Figure 5 ... 5
- Supplementary Figure 6 ... 6
- Supplementary Figure 7 ... 7
- Supplementary Figure 8 ... 8
- Supplementary Figure 9 ... 9
- Supplementary Figure 10 ... 10
- Supplementary Figure 11 ... 11
- Supplementary Figure 12 ... 12
- Supplementary Figure 13 ... 13
- Supplementary Figure 14 ... 14
- Supplementary Figure 15 ... 15
- Supplementary Figure 16 ... 16
- Supplementary Figure 17 ... 17

**Tables** ... **18**

- Supplementary Table 1. Software usability scores ... 18

**Notes** ... **19**

- Supplementary Note 1. Input transformations and method adaptation ... 19
- Supplementary Note 2. Perturbation generation and clustering sensitivity implementation ... 21
- Supplementary Note 3. Computational scalability ... 23
- Supplementary Note 4. Usability score and global score ... 25
- Supplementary Note 5. Consensus partitions and local agreement ... 27
- Supplementary Note 6. Cluster counts for unannotated datasets ... 28

**References** ... **29**

### Supplementary Fig. 1

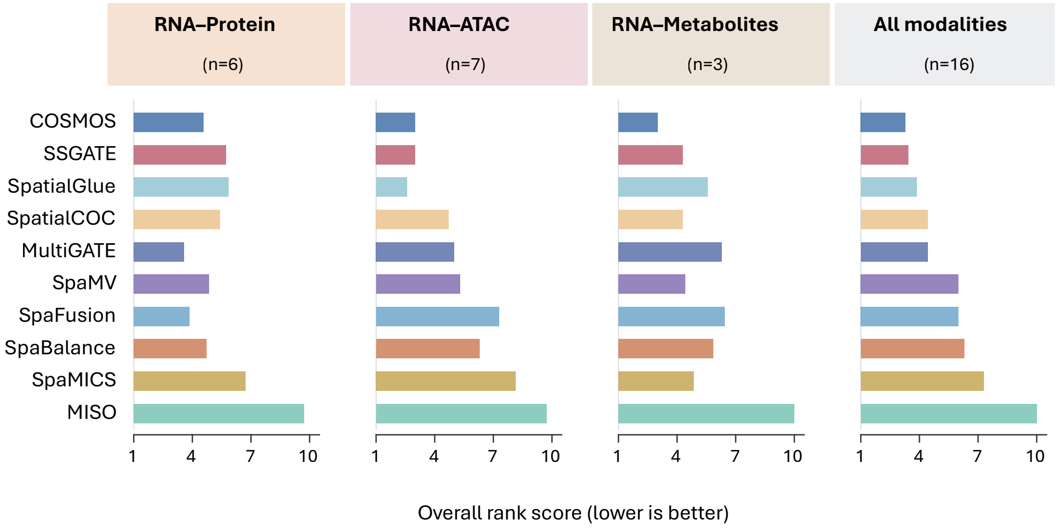

### Supplementary Fig. 2

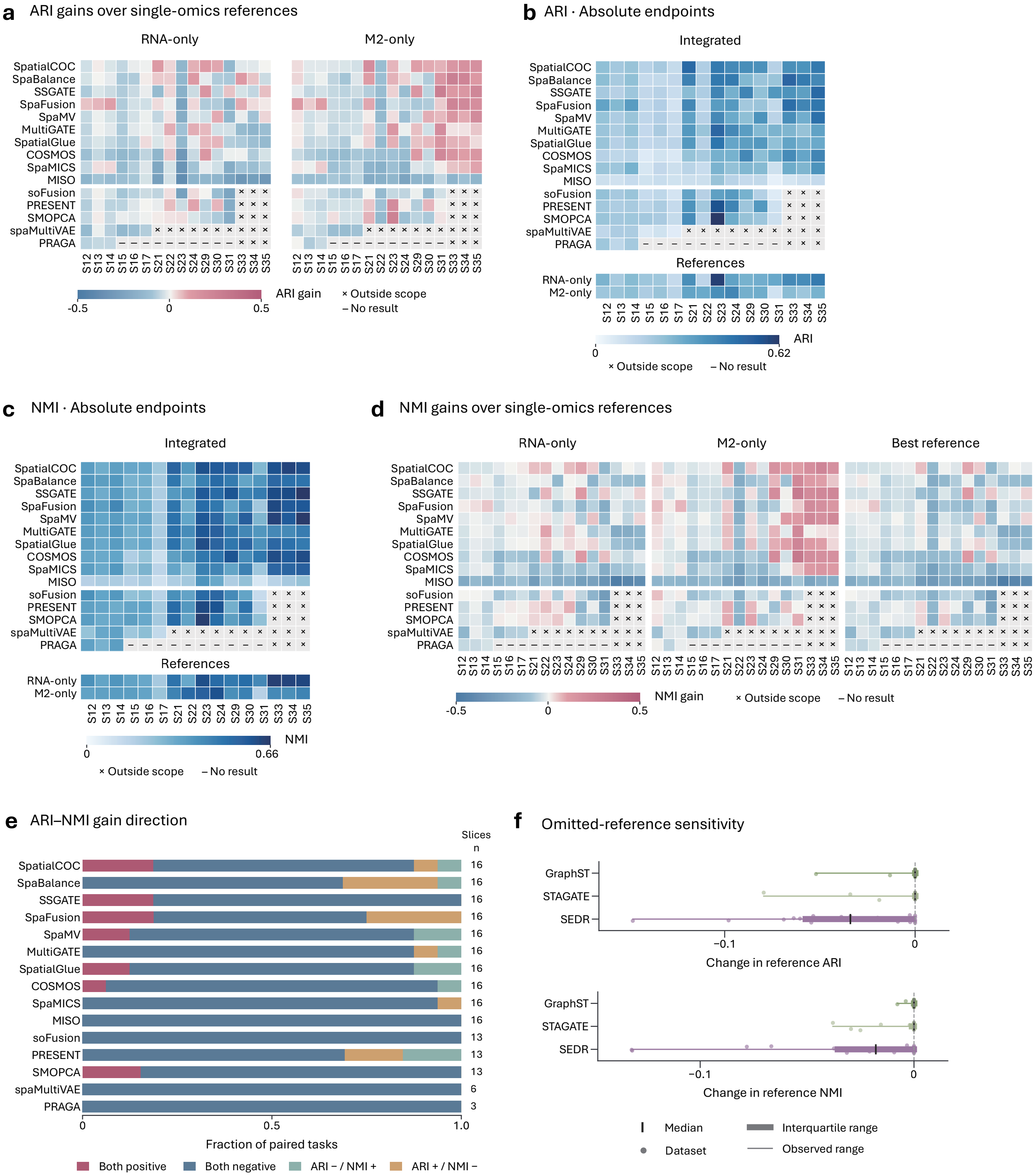

### Supplementary Fig. 3

**a** Technology-level gain heterogeneity

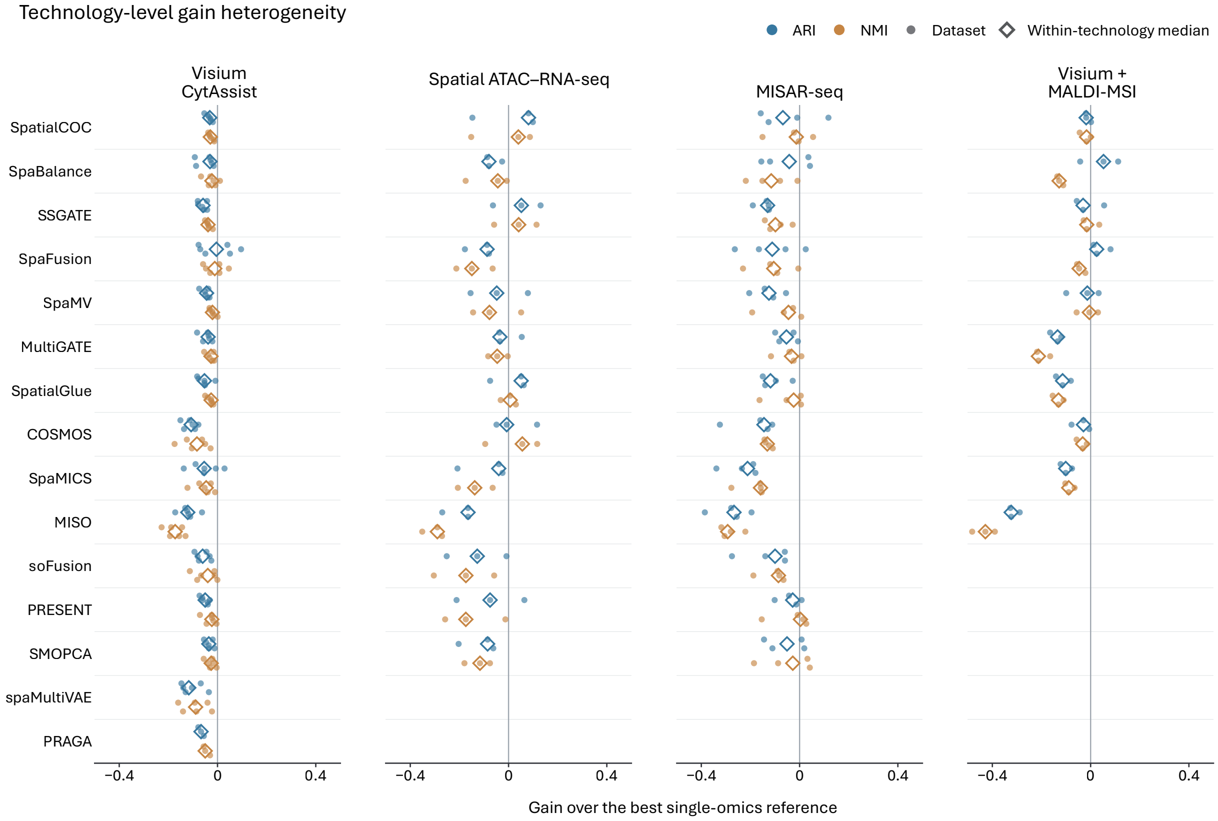


**b** Leave-one-technology-out sensitivity

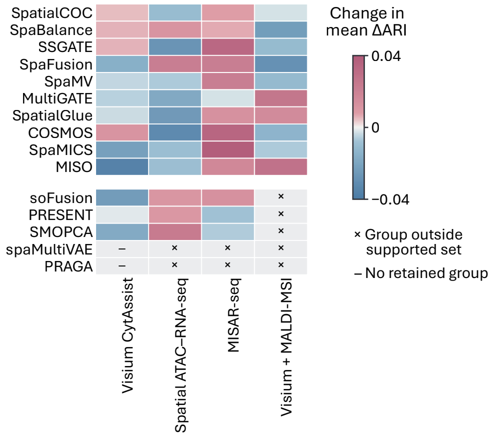

### Supplementary Fig. 4

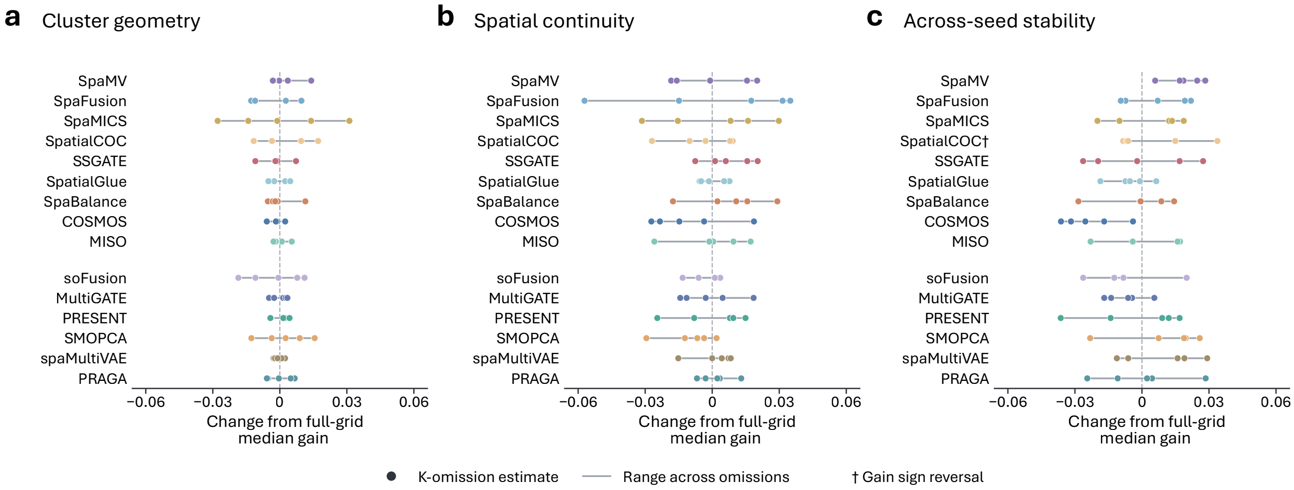

### Supplementary Fig. 5

**a** Observed perturbation effects

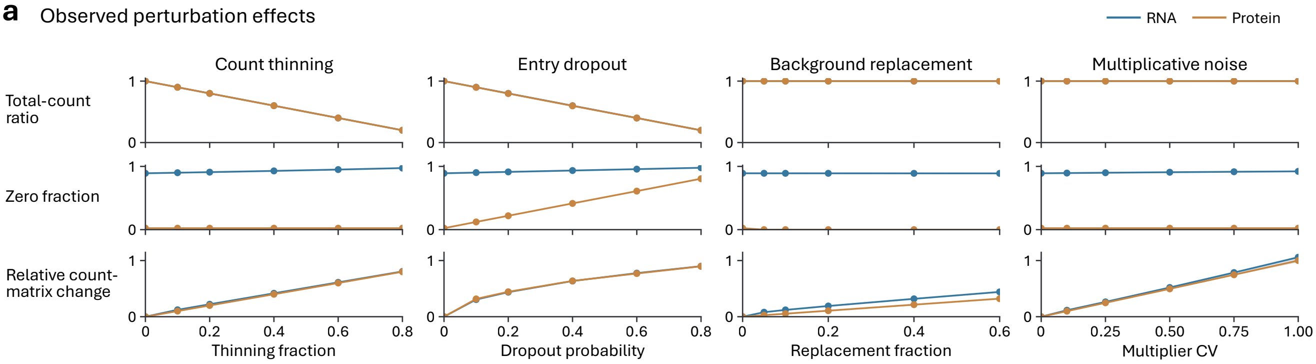

### Supplementary Fig. 6

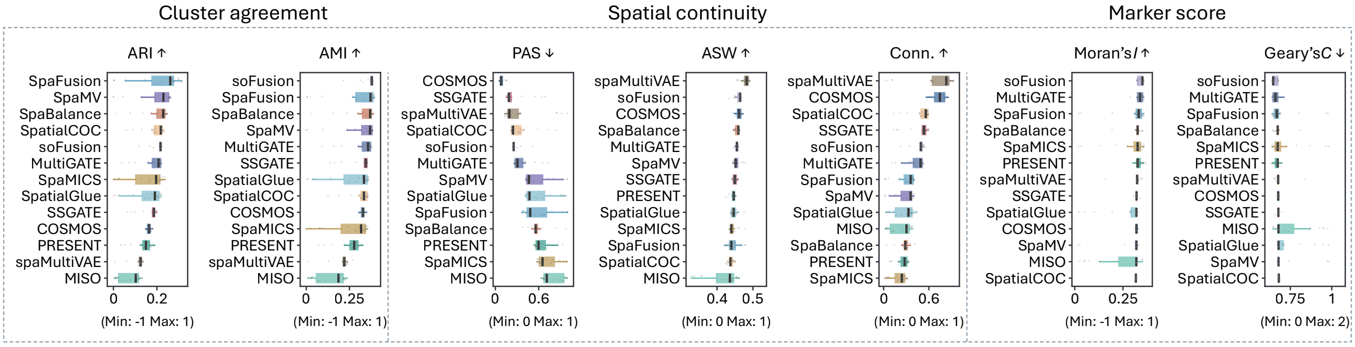

### Supplementary Fig. 7

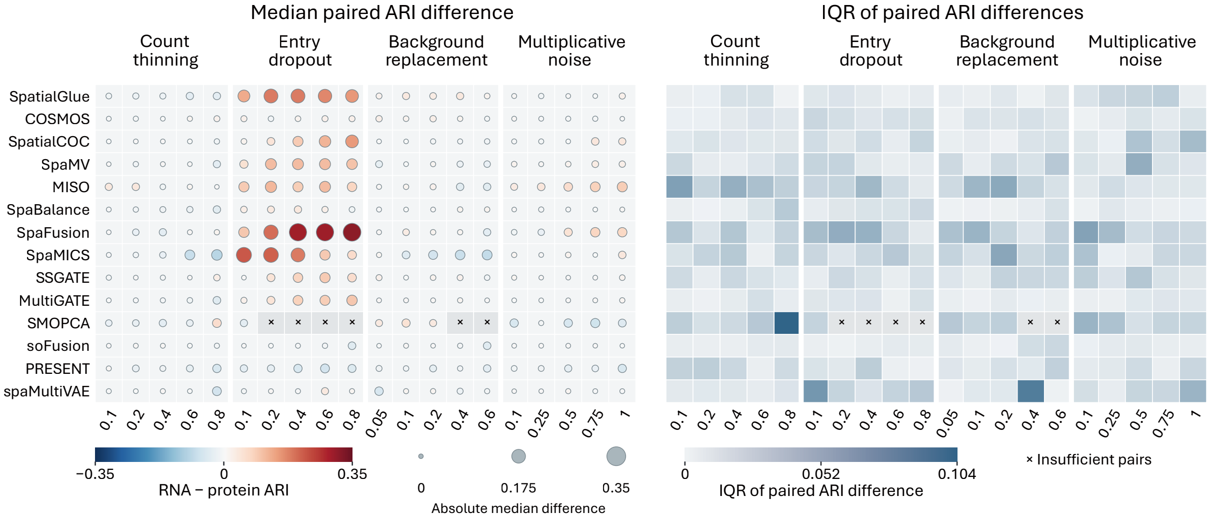

### Supplementary Fig. 8

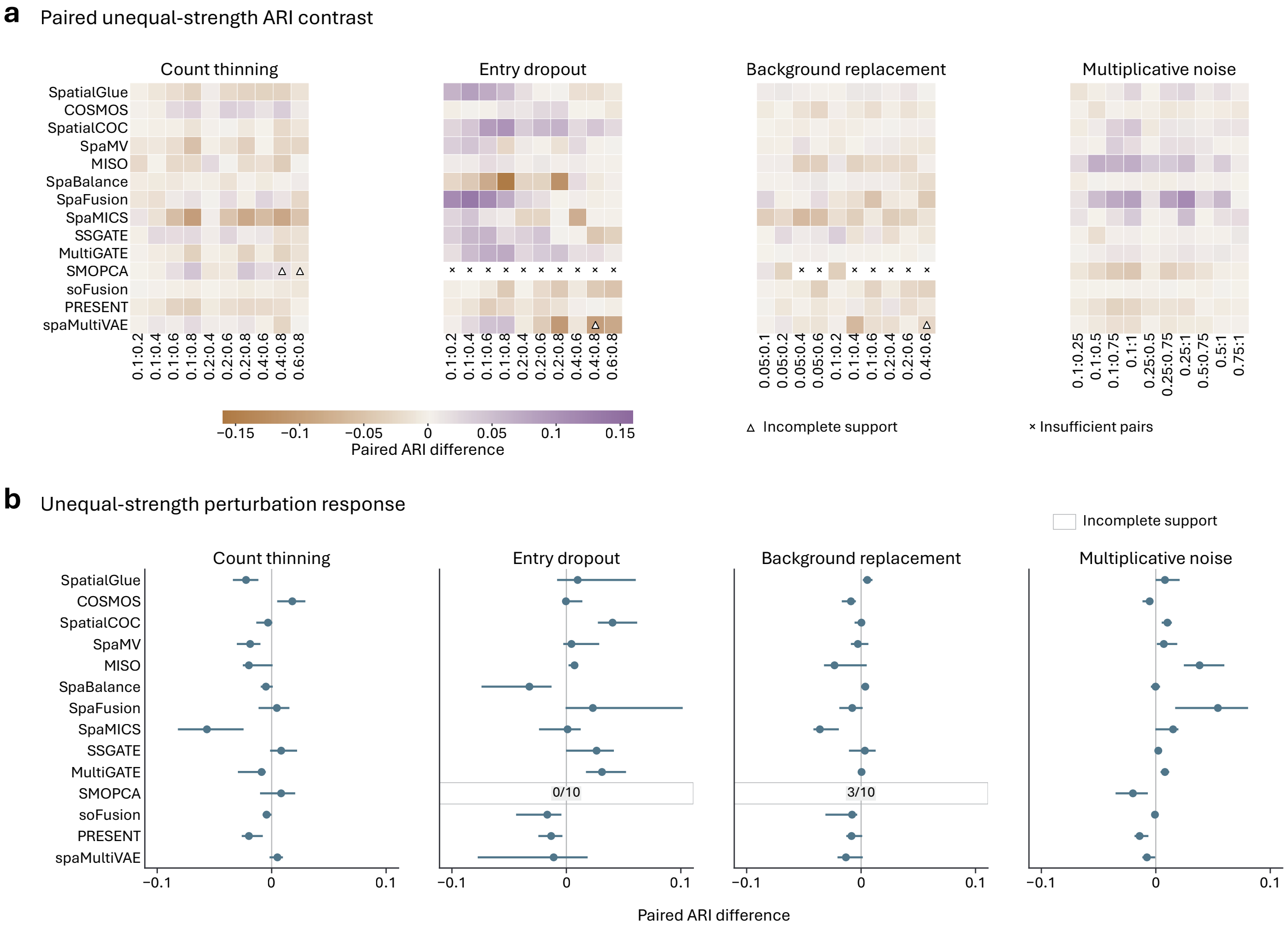

### Supplementary Fig. 9

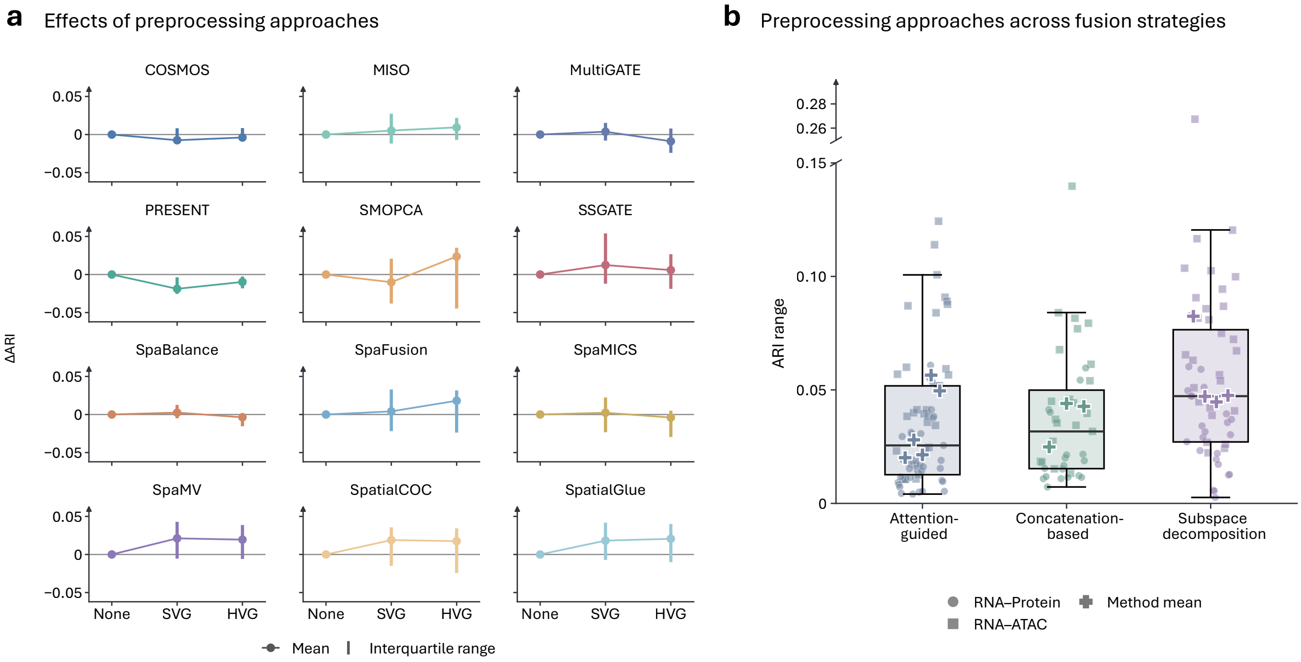



**c** Mean ARI across preprocessing approaches

| **Approach** | COSMOS | MISO | MultiGATE | PRESENT | SMOPCA | SSGATE | SpaBalance | SpaFusion | SpaMICS | SpaMV | SpatialCOC | SpatialGlue |
|---|---|---|---|---|---|---|---|---|---|---|---|---|
| **HVG** | 0.193 | 0.110 | 0.251 | 0.242 | 0.234 | 0.233 | 0.242 | 0.231 | 0.178 | 0.224 | **0.267** | 0.243 |
| **SVG** | 0.190 | 0.106 | 0.263 | 0.233 | 0.200 | 0.239 | 0.248 | 0.217 | 0.185 | 0.225 | **0.268** | 0.240 |
| **None** | 0.197 | 0.100 | **0.259** | 0.251 | 0.210 | 0.227 | 0.245 | 0.213 | 0.182 | 0.204 | 0.249 | 0.222 |

0.1 0.2 0.3 ARI (mean)

### Supplementary Fig. 10

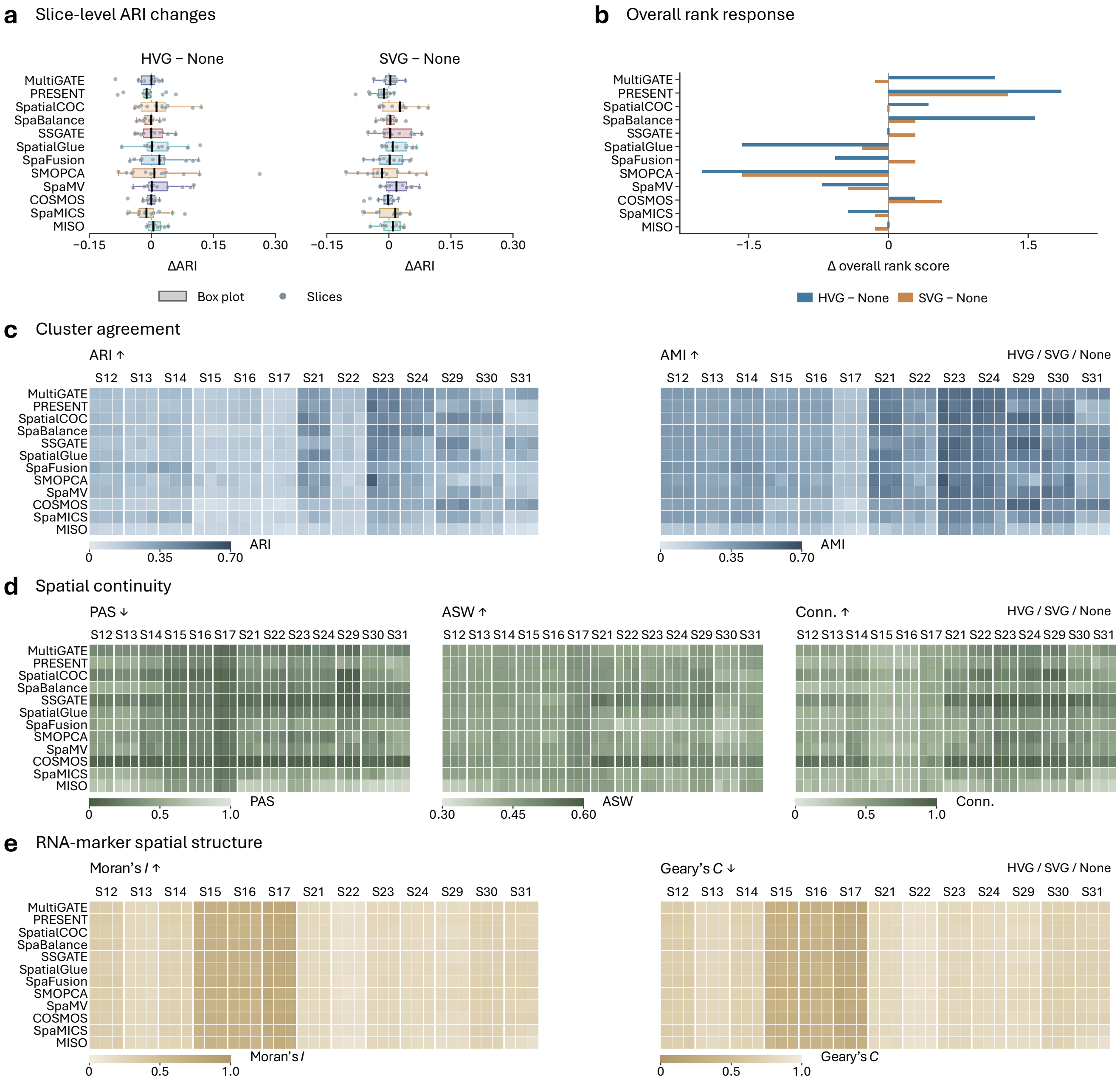

### Supplementary Fig. 11

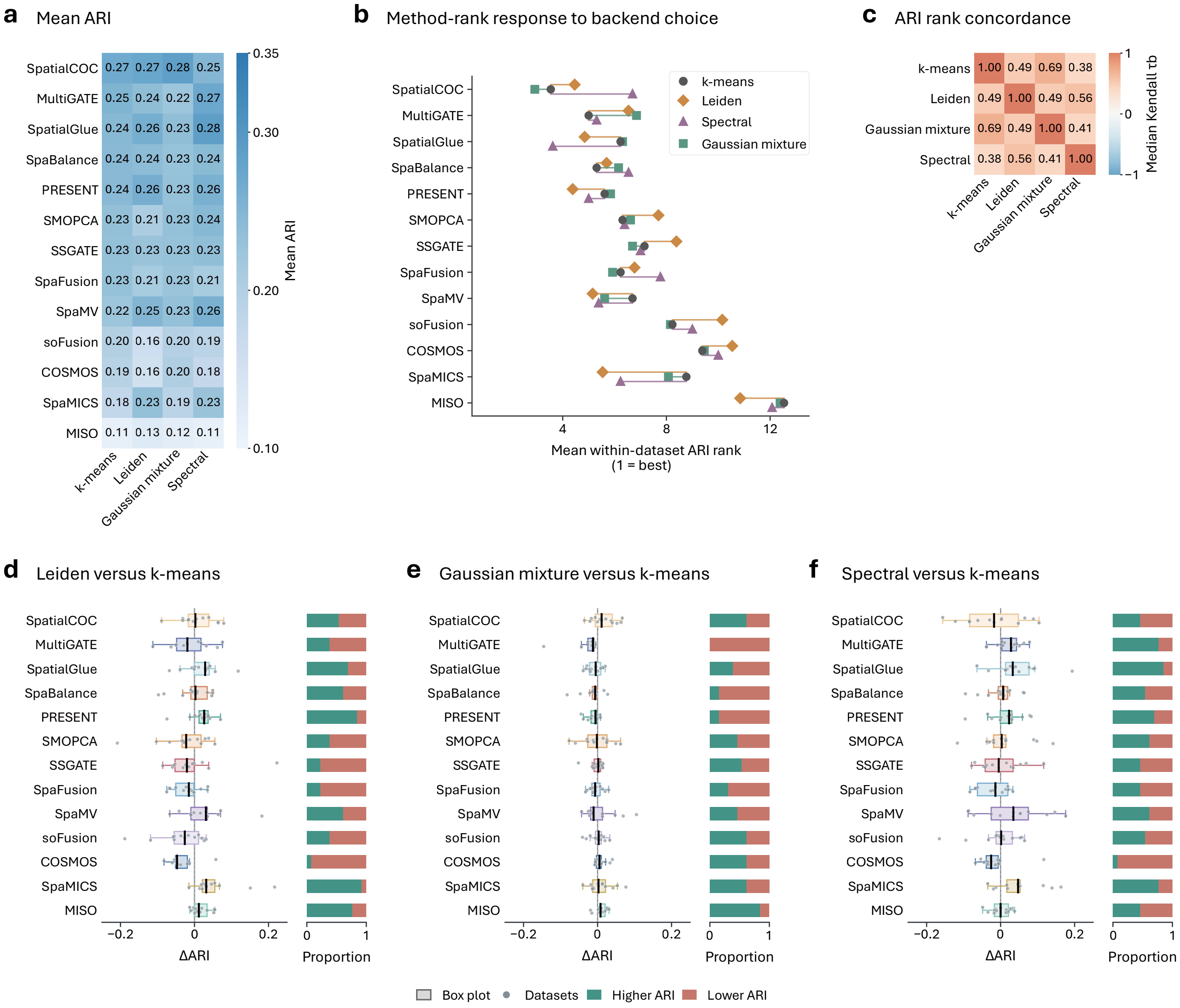

### Supplementary Fig. 12

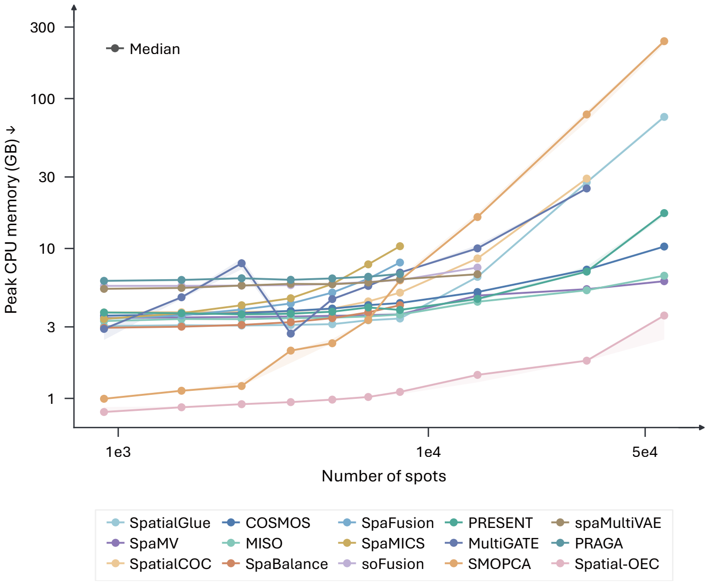

### Supplementary Fig. 13

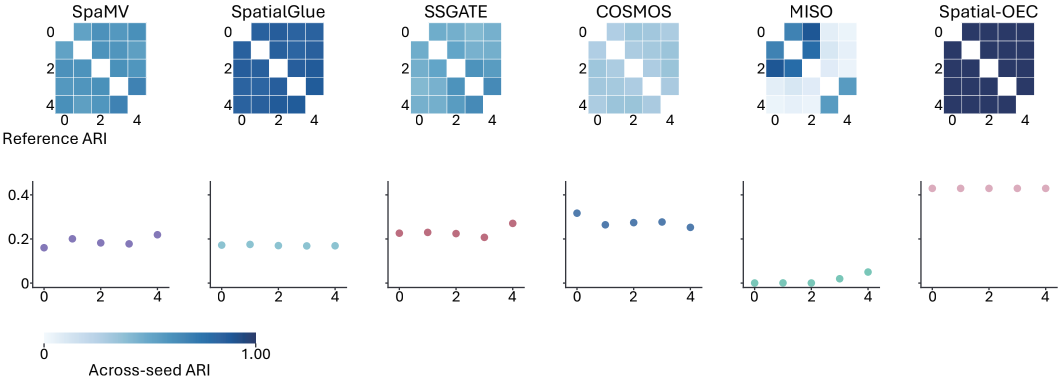

### Supplementary Fig. 14

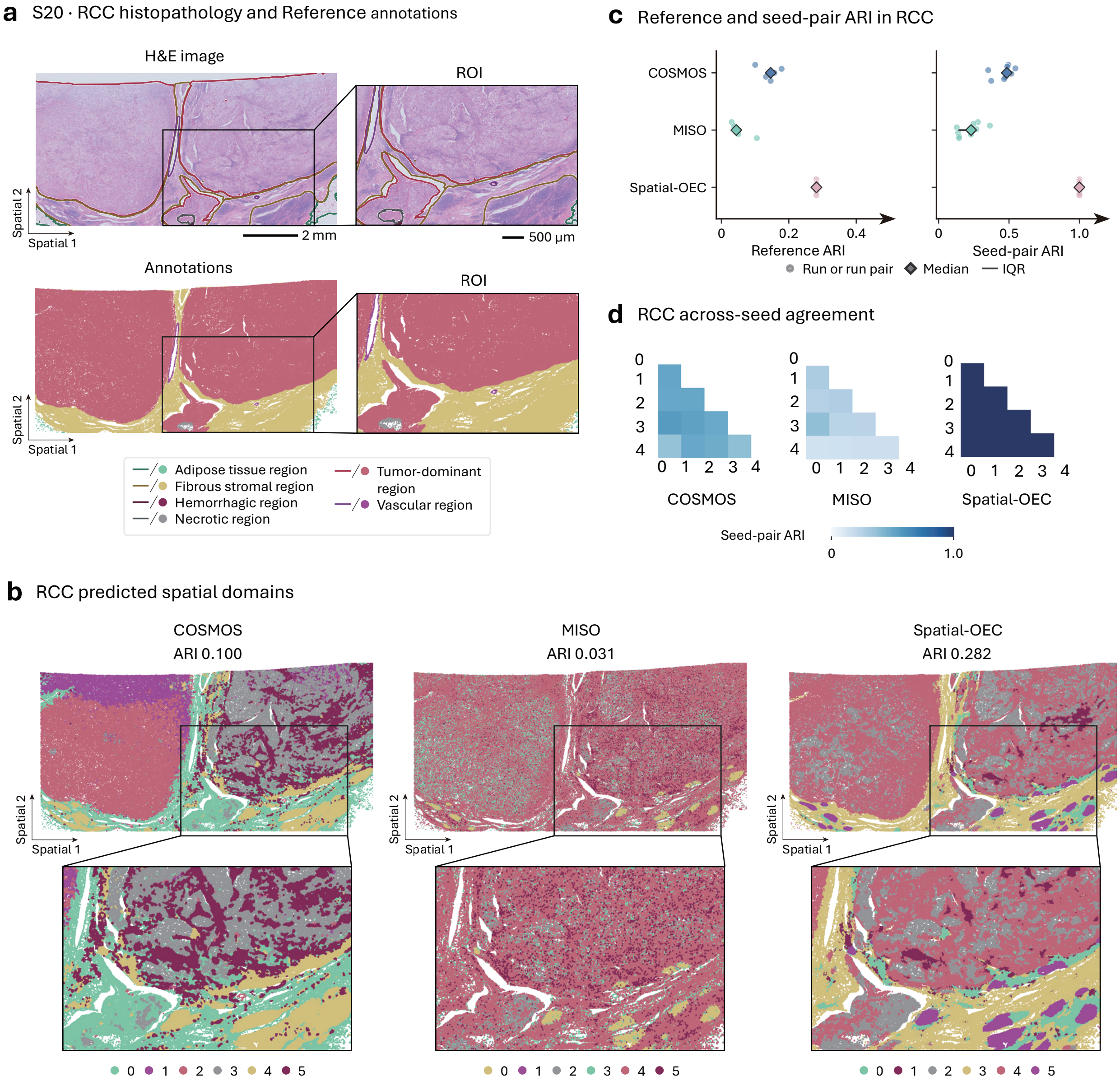

### Supplementary Fig. 15

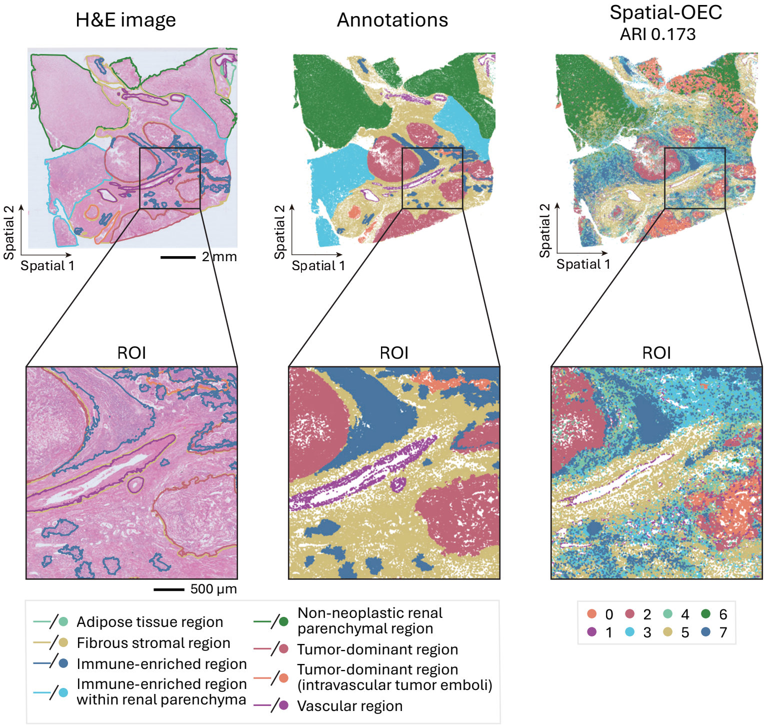

### Supplementary Fig. 16

**a** RNA and protein signals

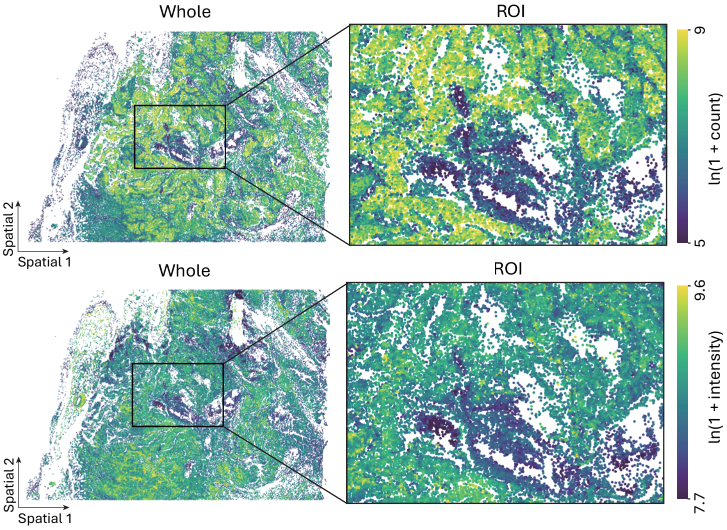


**b** Clustering across K in unannotated breast tissue

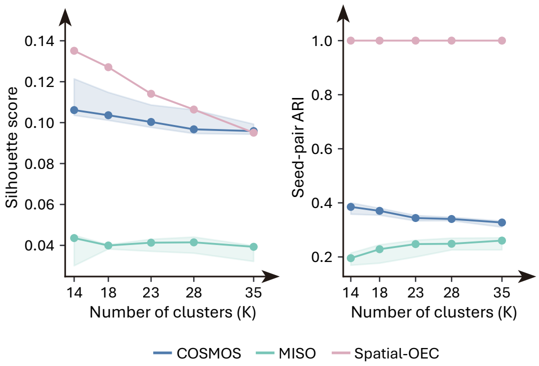


**c** S18 · Breast · Spatial clusters across K

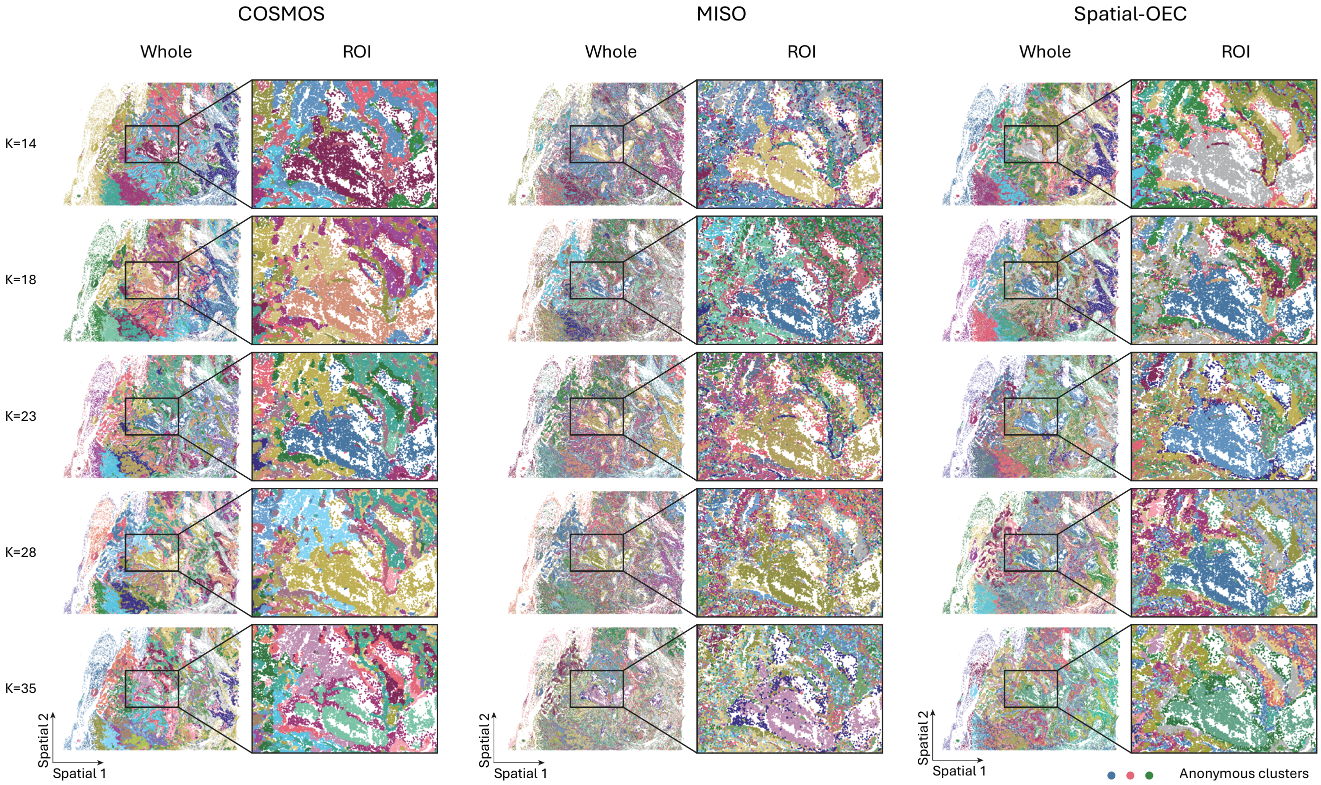

### Supplementary Fig. 17

| | Integration quality | Perturbation | ARI gain | Unannotated gain | RNA feature selection | Clustering backend |
|---|---|---|---|---|---|---|
| Method | Datasets | Mechanisms | Technologies | Datasets | Datasets | Datasets |
| SpatialGlue | 13/13 | 4/4 | 4/4 | 19/19 | 13/13 | 13/13 |
| COSMOS | 13/13 | 4/4 | 4/4 | 19/19 | 13/13 | 13/13 |
| SpaBalance | 13/13 | 4/4 | 4/4 | 19/19 | 13/13 | 13/13 |
| SpaFusion | 13/13 | 4/4 | 4/4 | 19/19 | 13/13 | 13/13 |
| MultiGATE | 13/13 | 4/4 | 4/4 | 15/19 | 13/13 | 13/13 |
| SpatialCOC | 13/13 | 4/4 | 4/4 | 19/19 | 13/13 | 13/13 |
| SpaMV | 13/13 | 4/4 | 4/4 | 19/19 | 13/13 | 13/13 |
| SpaMICS | 13/13 | 4/4 | 4/4 | 19/19 | 13/13 | 13/13 |
| SMOPCA | 13/13 | 1/4 | 3/4 | 11/19 | 13/13 | 13/13 |
| MISO | 13/13 | 4/4 | 4/4 | 19/19 | 13/13 | 13/13 |
| SSGATE | 13/13 | 4/4 | 4/4 | 19/19 | 13/13 | 13/13 |
| soFusion | 13/13 | 4/4 | 3/4 | 18/19 | — | 13/13 |
| PRESENT | 13/13 | 4/4 | 3/4 | 15/19 | 13/13 | 13/13 |
| spaMultiVAE | 6/13 | 4/4 | 1/4 | 11/19 | — | — |
| PRAGA | 3/13 | — | 1/4 | 7/19 | — | — |

Meets support rule  Incomplete support  Not in comparison cohort

### Supplementary Table 1. Software usability scores

Scores range from 1 to 5 per dimension. The mean weights all four dimensions equally. Figure 6 reports the rescaled mean, $(\text{mean} - 1)/4$.

| Method | Documentation | Code quality | Installation guidance | Example analyses | Mean score (1–5) |
| --- | --- | --- | --- | --- | --- |
| SpatialGlue | 4 | 3 | 4 | 5 | 4 |
| COSMOS | 4 | 3 | 3 | 5 | 3.75 |
| SpaBalance | 3 | 3 | 3 | 4 | 3.25 |
| SpaFusion | 2 | 4 | 4 | 3 | 3.25 |
| MultiGATE | 4 | 4 | 4 | 5 | 4.25 |
| SpatialCOC | 5 | 4 | 5 | 5 | 4.75 |
| SpaMV | 4 | 4 | 5 | 4 | 4.25 |
| SpaMICS | 2 | 4 | 4 | 4 | 3.5 |
| SMOPCA | 5 | 3 | 4 | 5 | 4.5 |
| MISO | 3 | 3 | 5 | 4 | 3.75 |
| SSGATE | 2 | 4 | 4 | 3 | 3.25 |
| soFusion | 4 | 3 | 3 | 5 | 3.75 |
| PRESENT | 5 | 4 | 4 | 5 | 4.5 |
| spaMultiVAE | 5 | 3 | 5 | 4 | 4.25 |
| PRAGA | 4 | 3 | 3 | 4 | 3.5 |

### Supplementary Note 1. Input transformations and method adaptation

#### Omics-specific preprocessing

All workflows used the same observations after filtering and alignment. For RNA and ATAC workflows with feature selection, we repeated selection after alignment. The table gives section-specific filters and feature limits.

| Tissue sections | RNA filters and selection | Omics filters and selection |
| --- | --- | --- |
| Human lymph node (S12–S14) and tonsil (S15–S17) | ≥80 genes/spot, ≥10 spots/gene, mitochondrial fraction <10% | Protein: ≥1 feature/spot and ≥1 spot/feature. Retain all passing features. |
| P22 mouse brain (S29) | ≥200 genes/spot, ≥200 spots/gene, mitochondrial fraction <10% | ATAC: ≥3 peaks/spot, $\geq \lfloor 0.01 \times N \rfloor$ spots/peak, up to 50,000 variable peaks |
| Human hippocampus (S31) and embryonic mouse brain (S21–S24) | ≥100 genes/spot, ≥20 spots/gene, mitochondrial fraction <10% | Same ATAC filters as S29 |
| E13 mouse embryo (S30) | Mitochondrial fraction <100%, ≥10 spots/gene | ATAC: ≥10 spots/peak, up to 50,000 variable peaks. Both omics: ≥200 features/spot if >1000 features remain. |
| Mouse brain (S33–S35) | ≥50 genes/spot, ≥3 spots/gene, mitochondrial fraction ≤38%. Up to 2000 variable genes. | Metabolites: ≥1 feature/spot, ≥3 spots/feature, up to 200 variable features |
| Human hippocampus (S32) | Finite values, nonempty observations, nonconstant features. Up to 3000 genes by variance. | ATAC: same filters, up to 50,000 peaks by variance |
| Human clear cell renal cell carcinoma (S19) | ≥5 counts and ≥5 genes/cell. Up to 200 variable genes (Cell Ranger). | Protein: total intensity ≥30, ≥2 channels/cell, cell area 5–350 $\mu m^2$. Retain all 27 channels. |

N denotes the number of spots before ATAC filtering. Mitochondrial fractions used unfiltered RNA counts. We removed mitochondrial and ribosomal genes for the first four rows. For S33–S35, we removed ribosomal genes, hemoglobin genes, and *MALAT1*.

For the standard RNA workflow, we selected highly variable genes from counts using Seurat v3[1] in Scanpy[2]. After library normalization to 10,000 and log1p transformation, we standardized selected genes, clipped values to [−10, 10], and retained up to 50 principal components.

We applied Seurat-style CLR across proteins within each observation. For S33–S35, we selected features before transformation and applied CLR to each metabolite across observations. For ATAC, inverse document frequency was the number of observations divided by the sum of the peak’s total count and $10^{-8}$. For feature-level inputs, we L1-normalized TF–IDF values within each observation, multiplied by 10,000 and applied log1p.

In S32, we ranked predicted RNA and ATAC features by variance and applied PCA separately to each standardized omics. In S19, RNA gene selection followed normalization and log1p transformation.

#### Method-specific implementation details

Most methods used reduced representations. PRESENT used selected counts, whereas MultiGATE and soFusion used normalized features. spaMultiVAE encoded scaled log-normalized RNA and log1ptransformed protein values and reconstructed the selected counts. For SMOPCA, we represented ATAC by gene activity, selecting up to 2000 genes independently of RNA feature selection after excluding genes detected in fewer than 25 observations.

MISO used dense affinity matrices for standard datasets and sparse matrices in the scalability experiments. SpaBalance used the smaller of the two input dimensions. We clustered the SpaMICS self-expression matrix and the concatenated corrected omics reconstructions from SpatialCOC.

RNA–metabolite inputs were outside PRAGA’s application scope. PRAGA yielded no evaluable result on several sections within its scope.

For the single-omics references, GraphST applied PCA to reconstructions from normalized features. STAGATE used normalized features with TensorFlow[3], and SEDR used reduced features with deep embedding clustering training.

### Supplementary Note 2. Perturbation generation and clustering sensitivity implementation

We varied RNA and protein perturbation strengths independently in human lymph node section A1 (S12, 3478 spots, 10 domains). For each mechanism, the $6 \times 6$ strength grid comprised one clean condition and 35 perturbed conditions. Five technical realizations were generated for each perturbed condition using distinct random seeds. The five realizations shared the same clean input, yielding 700 perturbed inputs across the four mechanisms. We held the coordinates, annotations, training, and k-means seeds (both 0) and target cluster count (10) fixed.

| Mechanism | Strength |
| --- | --- |
| Count thinning: removed count fraction | 0.1, 0.2, 0.4, 0.6, 0.8 |
| Entry dropout: removal probability | 0.1, 0.2, 0.4, 0.6, 0.8 |
| Background replacement: replaced count fraction | 0.05, 0.1, 0.2, 0.4, 0.6 |
| Multiplicative noise: coefficient of variation | 0.1, 0.25, 0.5, 0.75, 1 |

#### Data perturbation details

Within each realization, we held the perturbed matrix for one omics fixed while varying the strength for the other. Within each mechanism, we coupled random draws across increasing strengths using a master seed of 42.

*Count thinning.* We progressively thinned the counts by nested binomial sampling. At each step, the probability of retaining a count was the ratio of the current retained fraction to the preceding one.

*Entry dropout.* We drew one uniform random value on [0, 1] for each nonzero entry and set the entry to zero at every strength for which the dropout probability exceeded that value.

*Background replacement.* We removed increasing fractions of the original counts by nested binomial sampling. Within each observation, we redistributed the removed counts by multinomial sampling using feature frequencies pooled across observations in the unperturbed omics. Reassignments accumulated across strengths and preserved the total count for each observation.

*Multiplicative noise.* Each nonzero count was multiplied by a lognormal factor with mean one and the specified coefficient of variation, then stochastically rounded to an integer. Each entry reused the same standard normal and uniform draws across doses. Expected counts were preserved. Thinning, dropout, and multiplicative noise left original zeros unchanged.

#### Fixed-reference preprocessing

We fitted preprocessing parameters to the clean input and held them fixed across perturbations (see Methods). Each method received its usual input: PCA scores, normalized or scaled features, or selected counts. For spaMultiVAE, we retained the clean encoder scaling and coordinate ranges and divided each perturbed library size by the median clean total for that omics. PRAGA produced no finite embeddings under perturbation, leaving 14 methods for evaluation.

Marker scores[4] used the unperturbed RNA reference. For each omics, we compared the perturbed matrix $Y$ with the clean matrix $X$ across $N$ observations and $F$ retained features using total-count retention, the fraction of zero entries, and relative Frobenius change:

$$R_{\text{count}} = \frac{\sum_{i,j} Y_{ij}}{\sum_{i,j} X_{ij}}.$$

$$\text{ZeroFrac} = \frac{\sum_{i,j} 1\{Y_{ij} = 0\}}{N\ F}.$$

$$D_{\text{F}} = \frac{\| Y - X \|_{\text{F}}}{\| X \|_{\text{F}}}.$$

Here, $i$ denotes observations and $j$ denotes retained features. For each of these three metrics, we calculated the median and interquartile range (IQR) across the five technical realizations.

#### Implementation of clustering algorithms

We used scikit-learn[5] 1.7.2 and Scanpy[2] 1.11.2 with leidenalg for Leiden[6]. All four clustering algorithms used random seed 0.

| Backend | Settings |
| --- | --- |
| k-means | k-means++, 10 starts, Lloyd algorithm, ≤300 iterations, tolerance $10^{-4}$ |
| GMM | Diagonal covariance, one k-means start, ≤100 iterations, tolerance $10^{-3}$, covariance regularization $10^{-6}$ |
| Spectral clustering | 10-nearest-neighbor affinity, k-means assignment with 10 starts |
| Leiden | 15-nearest-neighbor graph from the full embedding, resolution 0.1–2.0 in steps of 0.1 |

For k-means, GMM, and spectral clustering, we specified the target number of clusters directly. For Leiden, we chose the resolution that produced the closest count, choosing the lower resolution in a tie. We retained the selected partition even when its cluster count differed from the target. If no valid partition was available, we recorded the result as missing.

### Supplementary Note 3. Computational scalability

#### Controlled RNA–protein simulations

To assess computational scalability, we simulated datasets with different numbers of spots while maintaining the same spatial arrangement of five domains. Starting from a $20 \times 20$ spatial domain template, we generated square grids containing 900, 1600, 2500, 3600, 4900, 6400, 8100, 14,400, 32,400, and 57,600 spots, with a coordinate spacing of $\sqrt{2}$. For each grid, we simulated both RNA and protein profiles using a random seed of 2026 + 100j, where j indexed the sizes in ascending order starting at zero.

Both omics shared the spatial domains. Negative-binomial counts combined observation depth, baseline feature abundance, and sparse domain effects. For mean $\mu$ and dispersion $\kappa$, the variance was $\mu + \mu^2/\kappa$. Depth and feature dispersion varied lognormally. RNA included on/off gating with bounded compensation and abundance-dependent dropout. Protein included observation-specific background mixing.

| Parameter | RNA | Protein |
| --- | --- | --- |
| Initial features | 18,000 | 31 |
| Mean depth; log-depth SD | 6000; 0.65 | 550; 0.60 |
| Baseline-profile log-SD; maximum feature share | 1.30; 0.006 | 1.15; 0.18 |
| Dispersion base; log-SD | 8; 0.60 | 10; 0.45 |
| Spatial effect SD; effect clipping | 0.80; [−2.5, 2.5] | 0.75; [−2.0, 2.0] |
| Marker-feature fraction; additive marker boost | 0.02; 1.8 | 0.15; 1.6 |
| Mean on-probability | 0.82 | — |
| Mean ambient fraction; allowed range | — | 0.16; [0, 0.8] |

#### Large-scale partition evaluation

For each training seed, we clustered the embeddings of all quality-controlled cells using k-means with ten initializations and a fixed clustering seed of 0. Cluster counts matched the number of annotated domains in the hippocampal section (S32, $K = 10$), renal cell carcinoma (RCC, S20, $K = 6$) and clear cell renal cell carcinoma (ccRCC, S19, $K = 8$). For the unannotated breast section (S18), we clustered each embedding at $K$ = 14, 18, 23, 28 and 35.

We calculated the adjusted Rand index (ARI) against manual spatial domain annotations for 39,986 of 49,372 hippocampal cells and against expert histopathological annotations for all 366,245 RCC cells and all 653,918 ccRCC cells. For hippocampus and RCC, we reported the median and interquartile range (IQR) across five training seeds. For ccRCC, we reported ARI for the Spatial-OEC partition shown in the map (training seed 0).

We assessed partition stability in the hippocampal, RCC and breast sections. For each method, section and cluster count, we calculated ARI across all quality-controlled cells for each of the ten pairs of partitions from five training seeds. We reported the median and IQR across pairs, with each run contributing to four pairs.

For the breast section, we calculated silhouette scores[7] using Euclidean distances in the embedding space and the same five spatially stratified subsamples of 5,000 cells across methods and cluster counts. At each cluster count, we took the median score across subsamples for each run and reported the median and IQR across five training seeds. Spatial maps showed partitions from training seed 0 and used a fixed region of interest for each section.

#### Run time limits and memory measurements

The controlled runs had a 24 h time limit. We reported the median and IQR of available resource measurements from successful runs. We sampled resident memory across the process tree every 0.1 s. For SSGATE, this measure counted shared memory pages more than once, so we excluded its peak CPU memory estimates from the simulation summaries.

### Supplementary Note 4. Usability score and global score

#### Usability score

For all 15 methods, we scored usability using official documentation, code quality, installation guidance, and example analyses by June 2026. Each dimension received one point plus one point for each criterion met (range 1–5), and Supplementary Table 1 gives the score for each of the four dimensions and their equally weighted mean.

| Dimension | Criteria (one point each) |
| --- | --- |
| Documentation | 1. Task, supported data, and intended use.<br>2. Input format, values, observation matching, and spatial inputs.<br>3. Parameter meanings and defaults, with example-specific overrides clearly distinguished.<br>4. Output meaning, dimensions or keys, and retrieval. |
| Code quality | 1. Identifiable API, command or script.<br>2. Separate model/training and supporting code units.<br>3. Checks for ≥2 invalid input or parameter types.<br>4. Automated tests with expected results. |
| Installation guidance | 1. Ordered installation or source-use instructions.<br>2. Runtime and framework or numerical library versions.<br>3. Direct dependencies and external runtimes.<br>4. Instructions consistent with installation metadata and repository files. |
| Example analyses | 1. Author-provided example for the task.<br>2. Complete workflow from input to output.<br>3. A documented way to obtain the input data and an interpretable expected output.<br>4. ≥2 distinct datasets or scenarios meeting criterion 3 in complete workflows. |

Finally, we calculated the Global score for the 10 methods with all five module scores, averaging the observed scores after module-specific normalization (20% per module).

#### Global score

We scored each module on its eligible subset of the 15 multi-omics integration methods. The table summarizes the calculation of each module score and the number of methods included in each module.

| Module | Score on the 0–1 scale | Eligible methods |
| --- | --- | --- |
| Integration quality | $(13 - Q)/12$, where $Q$ is the seven-metric mean rank on 13 common sections | 13 |
| Robustness | Mean of four normalized joint-perturbation ARI integrals (one median across realizations per mechanism) | 13 |
| Integration gain | Mean of four normalized gains: technology-weighted ARI and dataset-median geometry[7-9], continuity, and stability | 15 |
| Scalability | (12 − mean rank)/11 across four resource and size measures | 12 |
| Usability | (Mean of four rubric scores − 1)/4 | 15 |

For robustness and integration gain, we min–max normalized each endpoint across eligible methods. An endpoint with the same value for every eligible method received a normalized value of 0.5. For unannotated slices, integration gains required all five cluster counts and at least three valid training seeds. Higher signed gains and higher perturbation integrals received higher normalized scores.

At 8100 observations, we compared runtime, peak CPU memory, and peak GPU memory using the median across five training seeds for each measure. Shorter runtimes and lower memory use received better ranks. We also ranked methods by the largest input size they completed, favoring larger sizes. Ties received average ranks.

GPU memory was inapplicable to CPU-only MultiGATE and SMOPCA. SSGATE lacked comparable peak CPU memory (Supplementary Note 3).

### Supplementary Note 5. Consensus partitions and local agreement

To obtain a consensus partition for each method, we first compared its five seed partitions on observations with predictions in all five runs. The partition with the highest mean ARI against the other four served as the medoid. If multiple partitions shared the highest mean ARI, the one with the smallest seed ID was selected. The cluster labels in each partition were aligned to those of the medoid by one-to-one maximum overlap.

| Agreement (RNA-only, Omics 2-only, Integrated) | Outcome | Detailed outcome |
| --- | --- | --- |
| 111 | Retained | All-three agreement |
| 101 | Retained | RNA retained |
| 011 | Retained | Paired-omics retained |
| 001 | Rescued | Rescued |
| 100, 010, or 110 | Lost | Lost |
| 000 | No agreement | No agreement |
| Any prediction without consensus | No consensus | No consensus |

An observation received a consensus label if valid cluster labels were available from all five runs and at least three agreed after alignment. We recorded missing predictions and votes without a majority separately. We then matched each consensus partition independently to the reference annotations by one-to-one maximum overlap. A cluster with no positive-overlap match counted as a disagreement. For each observation, we encoded the agreement of the RNA-only, Omics 2-only, and integrated predictions with the reference annotation as an ordered triplet. In the above table, 1 denotes agreement and 0 denotes disagreement.

### Supplementary Note 6. Cluster counts for unannotated datasets

For each of the 19 unannotated slices, we evaluated five target cluster counts ($K$) around the value used in the original study. The table lists the five values for each slice.

| Unannotated section | Cluster counts (K) |
| --- | --- |
| DBiT-seq mouse embryo (E10), Visium CytAssist human breast tumor, spatial CITE-seq human skin | 6, 8, 10, 12, 15 |
| Spatial-CITE-seq human tonsil | 4, 6, 7, 8, 11 |
| SPOTS mouse mammary tumor | 5, 7, 9, 11, 14 |
| MISAR-seq E11.0 mouse brain (S2), Stereo-CITE-seq mouse thymus (n=4) | 5, 6, 8, 10, 12 |
| MISAR-seq mouse brain (E13.5 and E15.5, S2) | 7, 10, 12, 14, 18 |
| MISAR-seq mouse brain (E18.5, S2) | 8, 11, 14, 17, 21 |
| SPOTS mouse spleen (n=2) | 3, 4, 5, 6, 8 |
| Spatial CUT&Tag–RNA-seq (H3K27ac, H3K27me3, H3K4me3) P22 mouse brain | 8, 10, 13, 16, 20 |
| Visium + MSI human clear cell renal cell carcinoma (ccRCC) | 10, 13, 16, 19, 24 |
